# Changes in Hippocampal Activity Precede Spontaneous Central Apnea During Sleep

**DOI:** 10.64898/2026.12.25.776737

**Authors:** A. Limanskaya, R. Ojha, E. Levichkina

**Affiliations:** Institute for Information Transmission Problem, Russian Academy of Sciences, Moscow, Russia; Cognitiometry & Rehab Research Laboratories, Center for Advanced Technology Enabled Rehabilitation (CATER), Department of Physical Medicine and Rehabilitation, Christian Medical College, Vellor, Tamil Nadu, India; Department of Optometry and Vision Sciences, MDHS, The University of Melbourne, Parkville, Australia

## Abstract

Central sleep apnea reflects a transient loss of respiratory motor output, with the unclear contribution of supramedullary structures to its initiation. One of the potentially involved brain structures, the hippocampus, was the focus of our study. We asked whether hippocampal neuronal and network activity changed in association with spontaneous central apnea during natural sleep, particularly before apnea onset, which would distinguish participation in a network state initiating apneas from a purely downstream response to respiratory arrest.

Hippocampal single-unit and multiunit activity, local field potentials (LFP), epidural EEG, nasal airflow, respiratory movements, and eye movements were recorded across multiple sleep-wake cycles in two unanesthetized healthy adult cats. We analyzed 81 spontaneous central apneas, encompassing 247 single neurons and 50 multiunit groups. Firing changes were tested for pre-, during-, and post-apnea versus equal state-matched apnea-free intervals (Wilcoxon signed-rank test, p < 0.05), with within-background nonstationarity controls and FDR correction (Benjamini-Hochberg, q < 0.05); spectral power was analyzed using ordinary least-squares regression with cluster-robust errors and FDR correction.

Most apneas occurred during transitions between sleep states, irrespective of whether sleep was deepening or becoming lighter; additional events occurred during rapid eye movement sleep (REM), whereas relatively few occurred during stable slow wave sleep (SWS). Approximately one-third of hippocampal neurons changed firing before cessation of breathing. The summed proportions of neurons classified as responsive during or after apnea were approximately equal to the proportion classified as responsive before apnea; individual neurons could respond during more than one period. Multiunit changes were greatest during apnea and were characterized mainly by reduced population activity. Before apnea, both hippocampal local field potentials and epidural EEG showed increased 20-100-Hz power and reduced alpha power, accompanied by reduced hippocampal delta power. These effects could not be attributed to background non-stationarity.

Thus, spontaneous central apnea is preceded by coordinated changes in hippocampal neuronal firing and network activity. The hippocampus may therefore participate in, or provide an early readout of, a distributed network that permits respiratory arrest rather than responding only to its physiological consequences. These findings identify candidate neural precursors of central apnea and may inform studies of respiratory suppression, ictal apnea, and mechanisms relevant to sudden unexpected death in epilepsy.

## INTRODUCTION

Breathing is essential for life and, as such, is a highly integrative visceral behavior. Its automatic rhythm and motor pattern are generated by distributed pontomedullary circuits, including the pre-Bötzinger complex and interconnected respiratory groups that incorporate chemosensory and mechanosensory feedback and transmit respiratory drive to spinal and cranial motoneurons. At the same time, breathing is continuously adjusted to behavioral and emotional demands through inputs from the hypothalamus, amygdala, hippocampal formation, and cerebral cortex. Unlike most visceral functions, it can also be brought under voluntary control, as in breath holding, speech, or sniffing. Respiratory control is therefore better understood as a brain-wide network spanning the brainstem, limbic system, and neocortex rather than as the function of a single respiratory center (Schottelkotte and Crone, 2022; Krohn et al., 2023).

This interaction is bidirectional. Respiratory rhythm modulates neuronal excitability and oscillatory activity across widespread cortical and subcortical regions, including the hippocampus (Herrero et al., 2018). Nasal respiration can organize hippocampal oscillations and the timing of sharp-wave ripples, providing a possible mechanism through which breathing influences memory-related processing (Heck et al., 2019). Simultaneous recordings of hippocampal activity and respiratory, cardiac, gastric, and duodenal signals in freely behaving cats have further demonstrated hippocampal coupling with multiple visceral systems. Recent study also demonstrated particularly strong associations between hippocampal activity and high-amplitude respiratory events during slow-wave sleep (Levichkina et al., 2026). Thus, respiration is both an output of the nervous system and a rhythmic interoceptive signal capable of coordinating neural activity.

During sleep, breathing depends predominantly on automatic control and changes with vigilance state. Respiratory rate and variability differ between non-rapid eye movement (NREM or SWS) and rapid eye movement (REM) sleep and around transitions between states (Snyder et al., 1964, Sato et al. 2010, Gutierrez et al. 2016). These changes can occasionally include physiological central apnea events - transient cessations of airflow and respiratory effort that do not necessarily constitute a clinical central sleep apnea syndrome. This distinguishes central apnea from obstructive apnea, in which respiratory effort persists despite impaired airflow. Central pauses can occur in otherwise healthy subjects, particularly near sleep onset or after ventilatory overshoot, whereas recurrent central sleep apnea may result from unstable chemical feedback, impaired respiratory drive, medication effects, or neurological and cardiopulmonary disease (Dempsey, 2019; Javaheri and Badr, 2023). In naturally sleeping cats, spontaneous central apneas are accompanied by coordinated changes in heart rate and gastrointestinal myoelectric activity, with some cardiac changes beginning before respiratory arrest; this suggests that an apnea may be embedded within a broader, centrally organized visceral event rather than representing an isolated interruption of breathing (Limanskaya et al., 2020). A spontaneous central apnea is therefore a discrete neural event in which respiratory motor output temporarily ceases within a wider physiological context, but the supramedullary activity surrounding such events remains poorly characterized.

The hippocampus is principally associated with memory and spatial processing, but it also participates in autonomic and visceral regulation. Hippocampal influence on breathing is therefore a proposed indirect pathway, potentially involving interconnected forebrain and midbrain autonomic regions—including hypothalamic and amygdalar circuits and the periaqueductal gray (PAG)—that can in turn influence pontomedullary respiratory circuitry. The specific relay chain remains unresolved (Kishi et al., 2000; Castle et al., 2005; Schottelkotte and Crone, 2022; Levichkina et al., 2025). Consistent with such functional coupling, the firing of hippocampal neurons covaries with respiratory timing and respiratory period in humans (Frysinger and Harper, 1989; Levichkina et al., 2026). Experimental activation of discrete hippocampal sites alters breathing and cardiovascular activity, and stimulation of ventral CA1 can suppress augmented breaths or sighs (Ajayi and Mills, 2017; Ajayi et al., 2018).

Evidence from naturally behaving animals further suggests that hippocampal activity participates in transient respiratory events. In freely moving cats, hippocampal optical signals and low-frequency LFP activity changed around sighs and spontaneous apneas; increased activity preceded sigh initiation and the resumption of breathing after apnea (Poe et al., 1996). More broadly, hippocampal-brainstem communication is strongly dependent on sleep state. In mice, hippocampal sharp-wave ripples preceded pontine waves during NREM sleep, whereas pontine waves during REM sleep were coupled to hippocampal theta activity and followed by CA1 neuronal firing (Tsunematsu et al., 2020). These observations indicate that the direction and timing of communication between hippocampal and brainstem networks are reorganized across sleep states.

The possible influence of mesial temporal structures on breathing also has clinical significance. Electrical stimulation of the human hippocampus, amygdala, and neighboring mesial temporal regions can elicit central apnea, and ictal central apnea is common in temporal-lobe seizures and may precede other observable seizure manifestations (Lacuey et al., 2017, 2018, 2019). A complementary hypothesis proposes that visceral afferent signals reaching a highly synchronized and excitable hippocampal network during sleep may contribute to the initiation of epileptiform activity, providing a possible connection among sleep, interoception, temporal-lobe seizures, and cardiorespiratory disturbances (Pigarev et al., 2020; Levichkina et al., 2025). This proposed mechanism remains to be tested directly, and stimulation- and seizure-induced apnea cannot establish the role of physiological hippocampal activity during normal sleep.

It consequently remains unclear whether hippocampal changes associated with spontaneous central apnea are downstream responses to altered respiratory afference and blood gases, compensatory signals involved in restarting breathing, or an upstream manifestation of a sleep-dependent interoceptive network coordinating respiratory and other visceral functions. The present study addresses this gap by examining hippocampal single-neuron and multiunit discharge together with LFPs across 0.5-100 Hz during naturally occurring central apneas in unanesthetized cats. Specifically, we ask: Do hippocampal neuronal and network dynamics precede, accompany, or follow the cessation of respiratory effort, and are these dynamics dependent on sleep state?

## METHODS

We aimed to register naturally occurring episodes of central sleep apnea lasting over 3 seconds, to study neuronal activity in the hippocampus before, during, and after apnea episodes. Recording hippocampal activity with relatively high-impedance microelectrodes in a bipolar arrangement allows assessing action potentials of individual neurons or groups of cells, as well as LFPs in the vicinity of the electrodes. Each animal was studied for several months, enabling the collection of over 100 episodes of central sleep apnea overall, with 81 analysed in this paper after examining collected data for apnea duration, respiratory signal quality and artifact rejection. In addition, physiological functions necessary to assess the state of vigilance were co-recorded with hippocampal activity: breathing, heart rate, and eye movements. The animal was video-monitored during recording sessions to assess the presence of sleep episodes online using all co-recorded data displayed on the monitor along with the video, before off-line sleep staging.

### Animals involved

The study was conducted using two healthy adult female cats aged 2-5 years. The Russian foundations distributing scientific funding conduct an ethics evaluation of every research proposal prior to making a decision regarding financial support for a particular study. This evaluation is performed by the Council of Reviewers. Upon receiving funding support from the Russian Foundation for Basic Research (RFBR), an ethical assessment of the presented research was conducted also by the Institutional Scientific Councils of the IITP, Russian Academy of Sciences, guided by the Ethical Principles for the Maintenance and Use of Animals in Neuroscience Research (Zimmermann, 1987).

### Animal training

Before the recording phase could commence, the animals underwent a "shaping" stage, which involved gradual familiarization of each animal with the research team, the experimental environment, and the general laboratory space. The animals were allowed to move freely in the laboratory to explore the area for 2-3 hours daily for at least a week. They were fed by the members of the research team on the same table that was later used during the recording phase of the study. They were regularly petted by the members of the research team to reduce any stress associated with handling during experiments. In addition, they underwent veterinary examination and MRI of the head (1.5 Tesla). MRI scans allowed comparison of each animal’s brain with the standard atlas of the cat brain (Reinoso-Suarez, 1961; see Levichkina et al., 2021 for the details of the MRI-to-atlas alignment) to achieve correct positioning of the recording electrodes and avoid the need for histological reconstruction of the electrode tracks, which cannot be performed due to the longitudinal design of the study.

### Halo implant and surgical procedure

The team earlier developed a method of painless head fixation - the "halo implant" (Saalmann et al., 2007; Pigarev et al., 2009; Levichkina et al., 2021; Levichkina et al., 2026). The method is based on placing a circular structure (halo) outside the animal’s head that serves as the fixating element and harbors custom-made lightweight micropositioners for electrode placement. The halo is attached to the skull with 8-10 biocompatible screws used as pegs. These screws were blunted and implanted into the skull, avoiding piercing of the dura mater. The circular structure of the halo evenly distributes the force applied to the skull, and the screws are allowed to fuse with the bone, enabling stability of fixation during recording. Implantation surgery was conducted under general anesthesia. Xylazine (0.5 mg/kg, i.m.) was administered for premedication and analgesia. Anesthesia was then induced and maintained with Zoletil, 6 mg/kg i.m.. Additional 5 mg top-up doses were given as needed (approximately every 20 minutes) to sustain surgical levels of anesthesia. This was guided by changes in respiration and heart rates and the paw withdrawal reflex. The surgery lasted 2 hours.

The animal’s head was placed in a stereotaxic frame. The dorsal surface of the head was shaved, disinfected, and soft tissues were removed. The screws were implanted into pre-drilled holes 15 mm from the sagittal suture on both the left and right sides of the skull and connected by stainless steel wire to serve as the base of the halo frame. After that, the pre-manufactured frame (1 mm stainless steel wire reinforced with dental acrylic cement) was connected to the screws using dental acrylic cement, which was also used to create a thin covering layer on the skull surface. This surface was marked with Horsley-Clarke stereotaxic coordinates for future guidance of electrode placement. In addition, two EEG screw electrodes made of Elgiloy were implanted via 2 mm craniotomies above the frontal and occipital cortices.

After the surgery, the animal underwent recovery for several weeks; for the first 5 days after the procedure, a broad-spectrum antibiotic (Enrofloxacin, 2.5%, 0.2 ml/kg, subcutaneous) and analgesic (Meloxicam 1%, 0.1 mg/kg, oral suspension) were administered. After the recovery period, the animal was gradually trained using positive reinforcement to accept head fixation until it could sleep with the head fixed while adjusting its body posture freely. Once this level of training was achieved, the animal was briefly sedated with a single dose of Xylazine (0.5 mg/kg, i.m.), and two small (2 mm) craniotomies were made over the hippocampal areas. (Cat 1: Right: AP +5.5, LAT 9.0; Cat 2: Left: AP +5.5, LAT 3.0, Right АР +4.5, LAT 5.0), and sterile conical tubes filled with sterile bone wax were fitted to allow vertical insertion of the microelectrodes (Figure 1A). In addition, two 2 cm-high custom-made plastic microdrives were fitted to the halo frame, one per each craniotomy.

**Figure 1.**
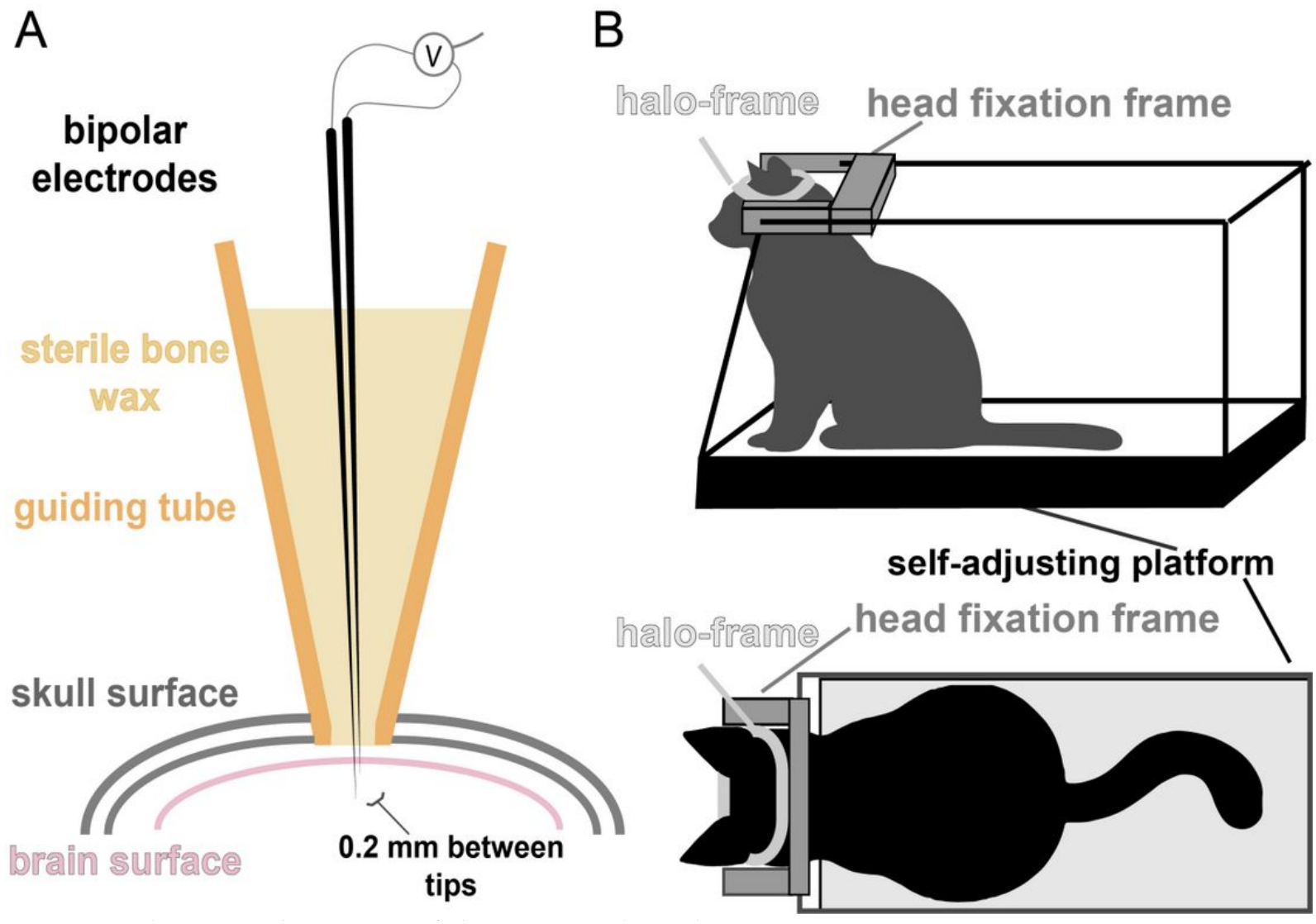
Schematic depiction of the approach to the experiment. A. Conical guiding tube and bipolar electrode for hippocampal activity recording. B. Head fixation and animal placement on the self-adjusting platform allowing the animal to change posture.

### Data acquisition

A single recording session commonly lasted 2-4 hours to include at least one, but often multiple, episodes of sleep. The animal was fed before head fixation to encourage postprandial sleepiness. Tungsten lacquer-coated bipolar microelectrodes with 1 MOhm impedance were used for recording neuronal activity from the dorsal hippocampi. The distance between the tips of the two microelectrodes in each bipolar pair was adjusted to 0.2- 0.3 mm. The signals were amplified by a bipolar amplifier (NeuroBioLab) in the 0.3-3000 Hz range and sampled at 10,000 Hz. The following parameters were co-registered for polysomnography: 1) EEG, using two skull-implanted screws, sampled at 1000 Hz; 2) ECG, using one of the skull-implanted screws and a 2 mm silver surface electrode placed at the torso, sampled at 200 Hz; 3) eye movements, using an infrared oculometer, sampled at 200 Hz; 4) respiration, with a piezoelectric belt, sampled at 200 Hz; 5) nasal airflow, via thermosensors placed in front of the animal’s nose, sampled at 200 Hz.

Figure 2 provides an example of raw co-recorded signals and demonstrates one episode of central sleep apnea.

**Figure 2.**
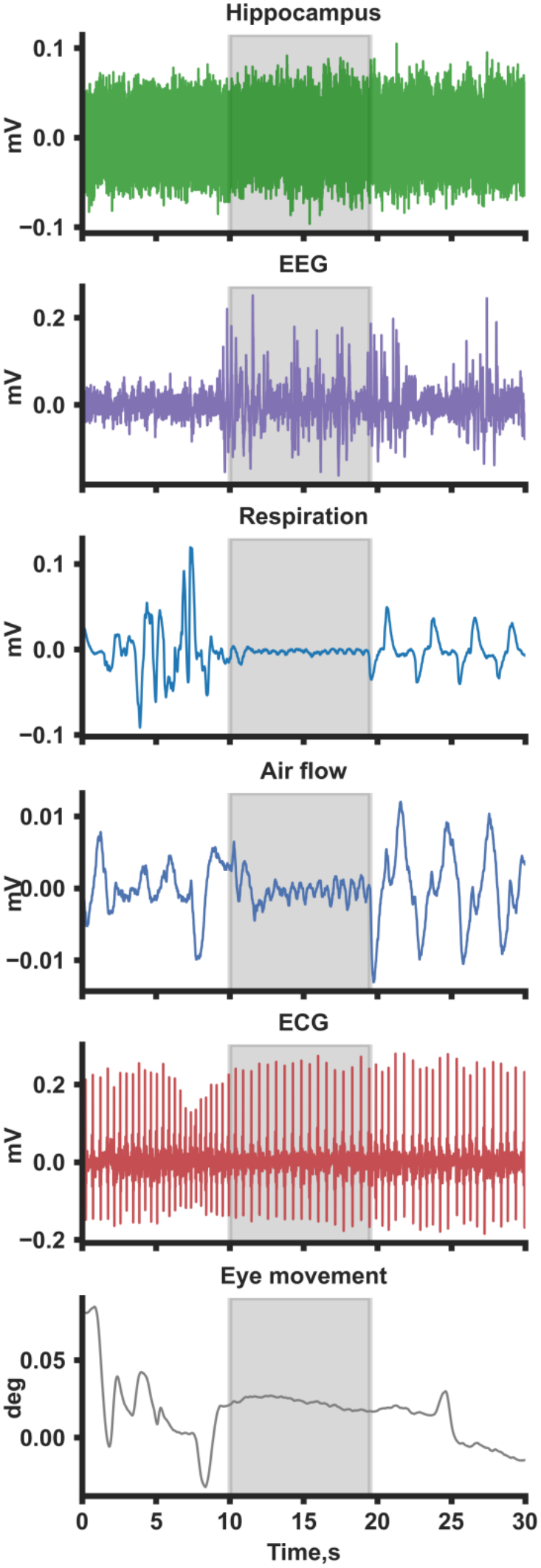
An example of all co-recorded signals surrounding a single episode of central sleep apnea (highlighted in grey).

Microelectrodes were advanced vertically by at least 0.2 mm before each recording session to sample a new group of hippocampal neurons. Data analysis was performed off-line using Spike 2 software (Cambridge Electronic Design) and custom-made Python 3 scripts.

### Data analysis

#### 1. General approach

We recorded multiple episodes of naturally occurring (in contrast to provoked) central sleep apnea. This design imposes a set of restrictions on the data analysis approach. Firstly, the number and duration of episodes per recording session varied, and the episodes were relatively rare in our healthy animals. Secondly, apnea episodes could occur during SWS, REM), or during transitions between these states. This dictated an analytical approach in which each episode was analyzed on its own without averaging activity across several episodes.

The other important consideration was related to finding appropriate control intervals of activity without apnea to match the state of vigilance of each registered apnea episode, including the ones that occurred during transitions between different states of vigilance.

#### 2. Apnea episodes

Each putative episode of apnea was characterized first according to the following criteria:

- Duration of breathing cessation;
- Sleep stage;
- Mean breathing rate within 2 minutes before the episode, as episodes happening with intervals less than 4-5 minutes can indicate the presence of irregular breathing accompanied by decreased blood O2 saturation rather than sleep apnea (Javaheri et al., 2013); we did not encounter such irregular breathing episodes in our animals;
- Sighing or bursts of movement before the onset of apnea episode, as this has been described as an event often preceding apnea in kittens (McGinty et al., 1979) and rats (Mendelson et al., 1988).

#### 3. Classification of the state of vigilance

Available literature provides inconsistent information regarding the typical stages of sleep during which central sleep apnea episodes are most frequent. Thus, Dempsey (2019) states that in human subjects these episodes mostly occur in SWS, stages N2 and N3, while Khan et al. (2014) indicates REM as the crucial stage for children. Rodent data also suggest the prevalence of episodes in REM sleep (Mendelson et al., 1988), while a study conducted in kitten demonstrated prevalence of apnea in the transitional state (McGinty et al., 1979). We assumed that apnea could happen at any of these states and phases.

To define the state and stage of sleep, we used EEG, ECG, breathing rate, amplitude and regularity, as well as eye movement data.

SWS was characterized by high-amplitude delta waves (0.3-3.5 Hz), a regular, relatively slow heart rate (<2 Hz), deep and regular breathing before and after apnea episodes, absent or slow eye movements. REM was defined by desynchronized EEG, high heart-rate variability, relatively shallow and variable breathing, an absence of body movements apart from occasional jerks, and rapid eye movements in the absence of wakefulness signs in the video of the animal.

Central sleep apnea was observed during SWS and REM; however, the highest frequency of apnea was found during transition between these states. This necessitated a clear definition of the transitional state described below.

#### 4. Definition of the transitional sleep stage

To analyze hippocampal activity and global epidural EEG, it was necessary to determine the phase and stage of sleep in order to identify changes associated with an apnea episode rather than changes driven by other factors such as increases or decreases in sleep depth. For the analysis of neuronal activity, it was also necessary to account for the sleep phase during which the apnea occurred, since neuronal firing rates vary across different sleep phases. Firing rates of the hippocampal neurons can be modulated by the theta rhythm; neurons fire more frequently and with greater spike rate variability during REM sleep, whereas during SWS they fire more synchronously (Miyawaki et al., 2019; Grosmark et al., 2012). There is also evidence for cortical and hippocampal neurons that are selectively more active either in SWS or in REM sleep (Kajiya et al., 2025).

As shown in our previous work (Limanskaya et al., 2020) and confirmed in the present description of apnea episodes (see Results), central sleep apnea occurs in the transitional sleep stage in more than half of all cases, i.e., its likelihood is higher during change in sleep depth (assessed by EEG delta power).

The transitional sleep stages could be subdivided into two types:

1. phase transitions, when high-amplitude slow-wave EEG activity is abruptly replaced by desynchronized EEG with high-amplitude sleep spindles, after which typical REM sleep stage follows, or conversely, REM sleep with a "flatish" EEG in which sleep spindles then appear, and deep sleep develops after the apnea (see Fig. 3A, C);
2. stage transitions without phase transitions, when REM sleep does not begin but sleep depth changes from deeper to shallower (stage N3 to N2) or in the reverse direction (see Fig. 3B, D).

**Figure 3.**
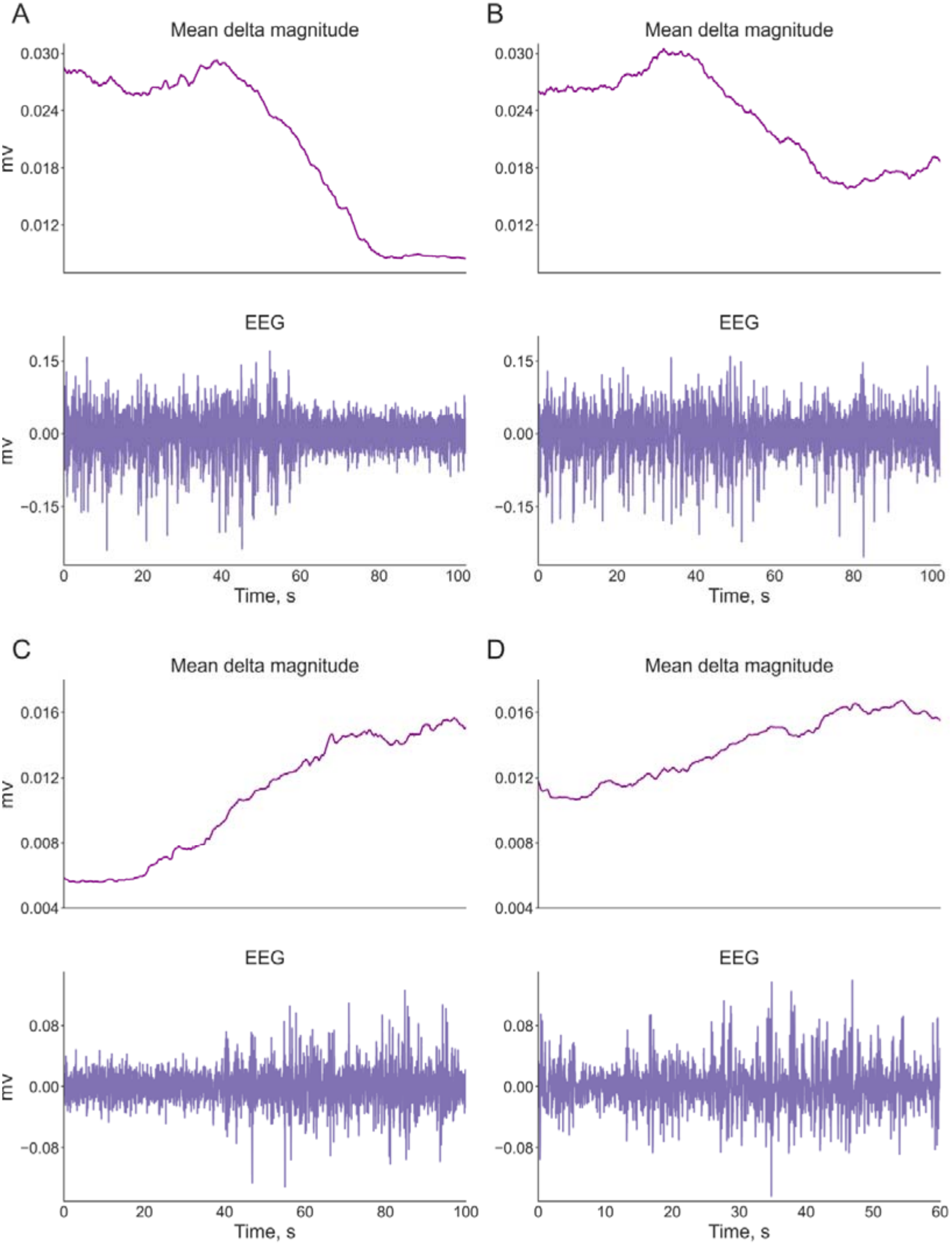
Four examples of transitional states, illustrated by EEG and delta power. A: Phase transition, SWS to REM B: Stage transition, N3 to N2. C: Phase transition, REM to SWS D: Stage transition, N2 to N3.

This approach to classifying sleep phases in the context of apnea was described by McGinty et al. (1979), which showed that the majority of central apnea episodes occurred during such "transitional periods," though without distinguishing between full phase transitions and stage transitions. Note that both phase and stage transitions can have different directions.

To standardize the analysis and select comparable sleep intervals without apnea to serve as the reference control, we applied the transitional sleep stage criterion described by Carrera-Cañas et al. (2019). A fourth-order Butterworth bandpass filter was applied to the epidural EEG in the 0.5-3.5 Hz range. After filtering, a root-mean-square transformation with a time constant of 0.05 s was applied to the signal, followed by smoothing with a time constant of 20 s. This produced a curve reflecting the amplitude of EEG delta-band activity over time. This curve shows a decline in the last seconds of SWS, reaching a minimum at the onset of wakefulness or transition into REM sleep (Fig. 3A). Segments with a steep slope of the delta power (where the amplitude change exceeds 70%) were defined as "transitional stage" (TS) of sleep. Two types of "transitions" are possible: an upward transition to deeper sleep (increased delta power) or a downward transition to lighter sleep (decreased delta power), as illustrated by Fig 3.

As described above, even when the amplitude of sleep depth change was less than 70% - i.e., when no full transition between SWS and REM was detected - we still accounted for these delta power changes, setting the minimum threshold for matching control sections of apnea-free sleep at 40-50% amplitude change (an empirical value). Thus, alongside the proper "phase" transitional sleep stages, we identified a "minor" transitional stage (where only sleep depth changes; one may assume a shift between sleep stages within a single phase, e.g., from drowsiness to SWS). This was done because it was found that even with a small change in delta power, the neuronal firing rate in different "parts" of this transition could be significantly different (Wilcoxon signed rank test, p < 0.05; see Fig. 4 for an example). This approach was also used for analyzing LFP and epidural EEG, in order to rule out the influence of sleep depth on the results.

**Figure 4.**
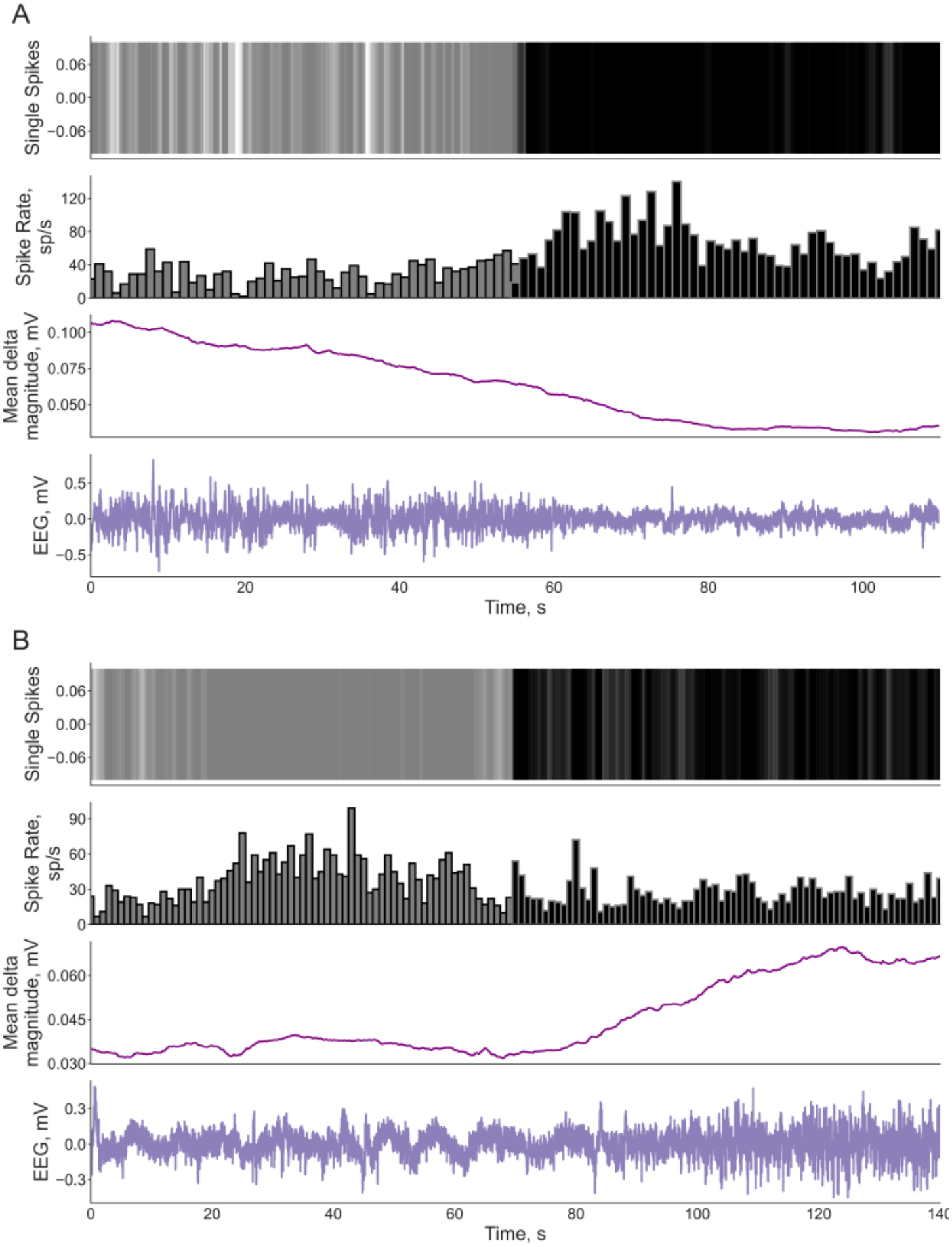
Spike rate changes of a single neuron during each half of the transition (ligh and dark grey, correspondingly). This cell had higher spike rate during REM. А. Deeper sleep to lighter sleep, <70% slope amplitude B. Lighter sleep to deeper sleep.

Thus, hippocampal activity before, during, and after cessation of breathing was compared to activity during intervals of the same sleep stage without apnea, recorded within the same session. In the case of a transitional stage, the analyzed segments had a similar slope angle of the delta-amplitude change curve to the one where the apnea episode occurred. Similarity of the slope was determined by the amplitude of delta power change and the duration of that change - i.e., the control segments had the same amplitude as the segment containing the apnea and were of similar duration (see examples provided by Fig. 5). Apneas occurred during transitions from deeper to lighter sleep and vice versa; therefore, in addition to the slope angle, the "direction" of the change was taken into account as well, namely, whether the delta-amplitude increased (an upward transition) or decreased (a downward transition). Eye movements, breathing depth, and heart rate regularity were also considered, as described above, to achieve the best possible matching of the sleep stage to apnea (see Fig. 5 A-D).

**Figure 5.**
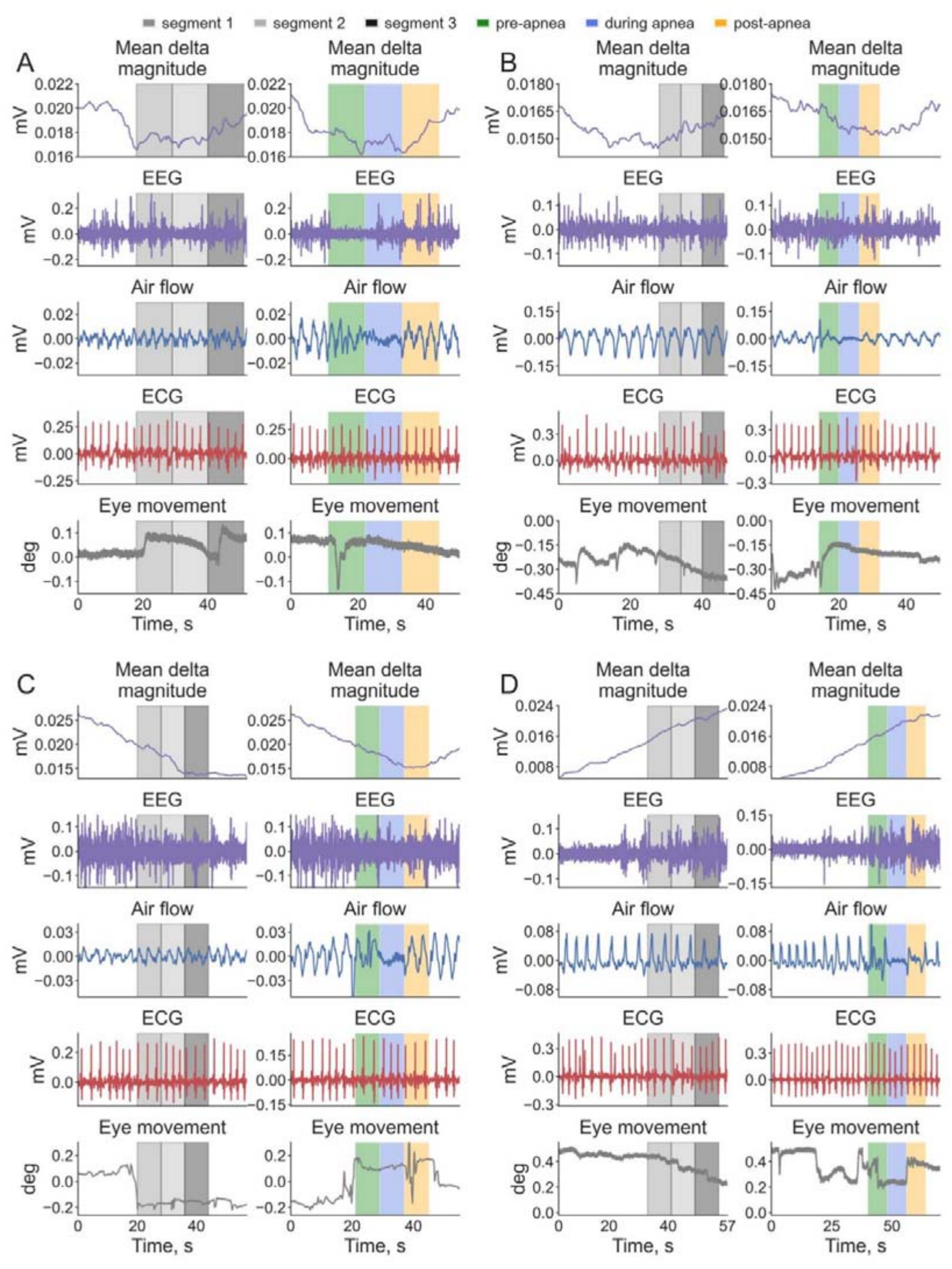
Matching control intervals to apneas by phase and stage of sleep. Each panel contains two columns: the apnea episode on the right and matching control interval on the left. In the right column, apnea is colour-coded in the following way: Immediately before cessation of breathing (in green), during cessation of breathing (blue) and immediately after breathing onset (orange). Corresponding control intervals are color-coded by different shades of grey. All matching intervals have the same lengths. A. Apnea during REM sleep. B. Apnea during SWS. C. Apnea during phase transition from SWS to REM. D. Apnea during phase transition from REM to SWS.

#### 5. Analysis of neuronal activity

Hippocampal activity was recorded bilaterally in Cat 2 and unilaterally in Cat 1 using pairs of closely spaced extracellular electrodes, forming a bipolar electrode. That allowed to study of a group of neurons in the vicinity of the electrode tips, as well as LFPs constrained to the vicinity of the electrodes. Raw signal sampled at 10 kHz with a broad bandwidth (0.3-3000 Hz) was bandpass-filtered offline in the 300-3000 Hz range to extract spiking activity (Buzsáki et al., 2021; Rey et al., 2015; Einav et al., 2012). To separate signals from different neurons whose activity was registered from the region of microelectrode pair insertion, we used Spike2 software (Cambridge Electronic Design Limited) (Fig. 6) with a built-in spike sorting algorithm based on the amplitude, polarity, and shape of a given spike template. A single recording yielded 7 to 11 separate neurons after template-matching. In cases of large spike amplitude variability, the procedure included an additional step: during the first step, cells with the biggest spike amplitudes were isolated and their spike shapes were subtracted from the signal, during the second step, smaller spike amplitudes were analysed and a separate set of neurons detected. We analyzed both the activity of individual neurons and the population activity of cells in the left and right hippocampi.

**Figure 6.**
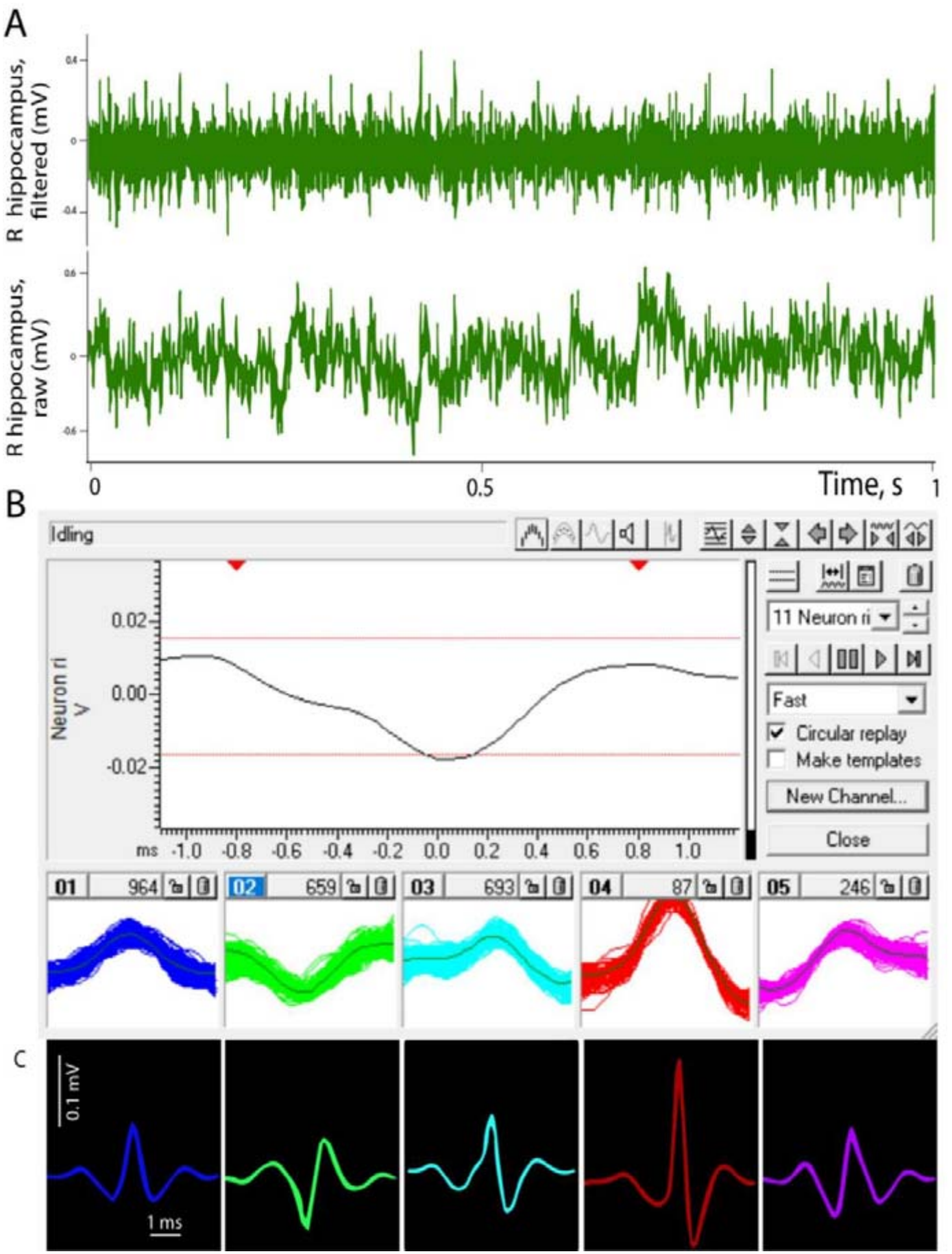
An example of the spike sorting procedure using Spike 2 software (CED). A. Raw (top panel) and band-pass filtered (300-3000 Hz, bottom panel) hippocampal activity. B. Templating window of the Spike 2. C. Resulting templates and averaged spike shapes for 5 spike-sorted cells.

To assess changes in neuronal activity along the development of an episode of central apnea, three time intervals were defined: before, during, and after apnea, each equal in duration to the apnea episode (3-15 seconds). The boundaries of these intervals were, respectively: the interval preceding cessation of breathing, the apnea itself, and the period immediately after breathing was resumed. We hypothesized that this approach would, on the one hand, allow assessment of the temporal dynamics of processes associated with apnea while accounting for the factor of variable episode duration, and, on the other hand, would not require empirical selection of segments for the analysis. Wilcoxon signed-rank test was used for further statistical comparisons of neuronal activity between matching control and apnea intervals, followed by Benjamini-Hochberg correction for multiple comparisons.

Control (background) intervals for comparison (in the same sleep phase but without breathing disturbances) were divided into three equal parts, analogous to the apnea segmentation described above (see Fig. 5), even though the background segments did not contain apnea. This subdivision into three analogous segments was made because we observed that neuronal activity over the course of a single sleep segment (both during the transitional stage and in continuous slow or rapid sleep) was often heterogeneous. To account for this heterogeneity, we also pairwise compared three sub-segments within the control intervals to each other (Wilcoxon signed-rank test, p < 0.05; Benjamini-Hochberg correction for multiple comparisons, q < 0.05).

For each of the three background segments without apnea and for each of the three intervals of apnea (before, during, and after breathing cessation, as described above), we calculated the neuronal firing rate in 100-millisecond segments. We then compared two sets of firing frequencies (FF) in the control and apnea segments using the Wilcoxon signed-rank test (p < 0.05) with the Benjamini-Hochberg false-discovery-rate (FDR) correction (q < 0.05). We also pairwise compared the three segments in the vicinity of apnea to assess activity changes within the apnea episode itself, using the same statistical tests.

Then, to ensure that the observed changes in neuronal FF were specifically associated with apnea episodes and were not merely a reflection of internal variability, we performed the following procedure. We compared the ratio of neurons demonstrating significant activity changes and non-responding cells in the intervals associated with apnea (before, during, after) with the similar frequency of significant modulations of the same cell between consecutive intervals belonging to a single background fragment. It did not matter at which exact stage the cell significantly changed its activity (before apnea, or when comparing Segment 1 against Segment 3), since we were interested in the overall variability of neuronal FF. Therefore, at the first step, we selected all apnea episodes and all background segments with at least one (out of three) significant change in neuronal FF.

Each neuron was then assigned to one of two groups: "apnea-responding" or "non-responding." Since the number of registered apnea episodes per neuron varied from 1 to 8 per recording session, we could not use a unified threshold for this classification. Instead, we applied a binomial test, asking the question: "If this cell was not associated with the phenomenon under study and its significant FF changes occurred purely by chance at a 5% false-positive threshold, how many episodes with significant activity changes can we expect for this cell relative to the number of registered apneas?" Neurons with changes exceeding this expected threshold were classified as "apnea-responding"; the remaining cells were classified as "non-responding." This approach ensures uniformity of classification for both cells observed during a single episode and neurons recorded across multiple apnea episodes.

We then constructed a 2×2 contingency table of "responding" versus "non-responding" separately for single-cell and multi-neuronal activity for both the within-background comparison and the apnea-background comparison, and applied the McNemar test (suitable for paired measurements, p < 0.05) to evaluate whether the number of neurons demonstrating an apnea-specific response (significant during apnea but not in within-background comparisons) exceeded the number of neurons demonstrating the reverse reaction (significant in background comparisons but not during apnea). The analysis was performed independently for the two background periods, since only half of the apnea episodes had two matched background segments, while the rest had only one.

#### 6. Analysis of LFP

Spectral characteristics of LFP are sensitive to transitions between sleep stages, also reflecting "long-range interactions" of the hippocampus with the cortex and other brain structures. Some frequency ranges of the LFP power spectrum may be modulated or frequency-synchronized with respiration and other visceral activities (Levichkina et al., 2026). Poe et al. (1996) demonstrated that global hippocampal CA1 activity increases several seconds before the onset of apnea and 1.5 seconds after the resumption of breathing. Moreover, the spectral power in the 3-6 Hz range increases before both apnea and sighing (frequencies above 12 Hz were not analyzed by Poe et al.).

To analyse LFP changes acompanying apnea, raw hippocampal signal was low-pass filtered using a Butterworth IIR (recursive, infinite impulse response) filter with 250 Hz cut-off. LFPs were analysed before, during, and after apnea and compared with activity in the same sleep stage without apnea. We used the same time segments for the analysis of both neuronal and LFP background activity. Thus, spectra were constructed for three segments of equal durations corresponding to the apnea duration: before cessation of breathing, during, and after apnea, as well as for the background segments without breathing disturbances (excluding hypopnea segments) in the same sleep phase as the apnea. The segment for background activity analysis was therefore three times the apnea duration. To obtain power spectra, we used the *psdmultitaper* function from the MNE library for Python 3 (the number of windows/tapers was selected automatically, with spectral normalization enabled) for 2-second intervals, which providesdat least two spectra for averaging (only two apnea lasted 3 s; therefore only one spectrum was obtained for them, the rest of the episodes were >4s) and sufficient frequency resolution. The obtained spectra were normalized to unit area. For this, each power spectral density value at each frequency was divided by the sum of all values multiplied by the frequency resolution. Thus, the total area under the spectral curve became equal to one. This procedure allows comparison of spectra with one another, neutralizing the influence of signal amplitude, which may vary between recording sessions, while focusing on the distribution of energy across frequencies.

We then averaged the obtained spectra within each analyzed segment (before, during, after apnea, or control segment), and for each averaged spectrum calculated the sum of power spectral density (area under the curve) in the following frequency bands: Delta: 0-3.5 Hz; Theta: 3.5-7.8 Hz; Alpha: 7.8-14 Hz; Beta: 14-20 Hz; Gamma (broadband high-frequency activity): 20-100 Hz (similar frequency band boundaries were used in the cat study by Carrera-Cañas et al., 2019). Thus, for a single apnea episode, we obtained a set of spectral power values across the five frequency bands for each of the three periods associated with apnea and for each of the three segments of one or two background segments.

The global EEG signal was analyzed in a manner analogous to the LFP analysis described above.

#### 7. Approach to statistical dependencies

We used ordinary least-squares (OLS) regression with the cat identifier included as a fixed-effect dummy variable to account for the variation imposed by an animal, estimating a separate intercept shift for each cat, combined with cluster-robust standard errors clustering on apnea episode (Lee and Pustejovsky, 2024; Sladekova and Field, 2025). This combination yields unbiased coefficient estimates (OLS) and corrects standard errors under clustered data conditions, while avoiding the unstable variance estimation that LMM would produce with n = 2.

The study used data from two cats, of which one had a substantially larger number of registered apnea episodes (68 versus 13, a difference attributable to the duration of observation rather than individual characteristics of the animals). Moreover, the frequency bands within a single power spectrum were not independent from each other, and the three consecutive time segments (before, during, and after apnea) were compared against the background, creating temporal dependence as well. To account for these dependencies, a linear mixed-effects model (LMM) would be the natural choice, as it handles dependent, clustered, and hierarchically structured data (Nakagawa and Hauber, 2011).

In such models fixed effects are measurements whose levels are directly of interest, with a mean effect estimated for each level, while random effects are factors whose levels represent a random sample from a larger population; we do not estimate effects for each level individually but account for how much they vary around the overall mean.

With only two animals, however, a random animal choice effect would be estimated from just two levels (2 animals), which is insufficient for reliable variance estimation. We therefore used ordinary least-squares (OLS) regression, including cat identifier as a fixed-effect "dummy variable" to control for systematic differences between animals, estimating a separate intercept shift for each cat, with cluster-robust standard errors, treating apnea episodes as clusters (Lee and Pustejovsky, 2024; Sladekova and Field, 2025). This combination yields unbiased coefficient estimates (OLS) and corrects standard errors under clustered data conditions, while avoiding the unstable variance estimation that LMM would produce with n = 2.

The model was the following:

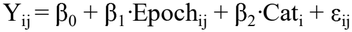

where Y_ij_ is the power (sum of power spectra within a frequency band) for observation j within episode i; Epoch is a categorical variable with four levels (control, before, during, after apnea), with control serving as the reference category; Cat is a dummy variable accounting for differences between the two animals. The errors ε_ij_ are assumed to be correlated within each episode but independent between episodes. The formula can be represented in a simplified form as:

power~ C(Epoch) + C(Cat_ID)

Then we applied a correction to account for the grouping of observations within a single apnea episode - cluster-robust standard errors (Cameron-Trivedi "sandwich" estimator). Cluster-robust standard errors allow obtaining correct standard errors for the coefficients even in the presence of error correlation within a cluster (in our case, within an apnea episode). Unlike conventional standard errors, they do not require the assumption of independent observations and correctly account for the fact that measurements within a single apnea episode are not independent. The estimator was computed using the following formula:

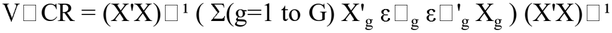

where V^CR is the cluster-robust covariance matrix estimator; G is the number of apnea episodes (clusters); X_g_ is the matrix of regressors for each episode g (each row in the matrix is an observation, columns represent characteristics of that observation - which apnea period or control it belongs to, and which cat); ε_g_ is the vector of residuals - differences between the actual power value and the model-predicted value - in that episode.

To account for the finite number of clusters, we applied the correction (G/(G−1))·((N−1)/(N−K)) (Cameron & Trivedi, 2005), where G is the number of clusters (apnea episodes = 81), N is the number of observations (4 per episode, total = 324), K is the number of estimated parameters (namely, three intervals, background, and the cat identifier). The degrees of freedom were defined as G−K (number of clusters minus number of estimated parameters), which allows a more stringent test of hypotheses and reduces the risk of false-positive results.

For all five frequency bands and the three pairwise comparisons of apnea periods with control segments, we further applied the Benjamini-Hochberg correction for multiple comparisons (q < 0.05).

Assessment of the influence of the sleep stage on spectral characteristics of global EEG and hippocampal LFP is described below.

The available literature suggests that changes in LFP activity accompanying apnea may differ depending on the sleep stage during which breathing cessation occurred (Kocak and Telatar, 2026). Although our data processing approach was designed to minimize the effect of sleep stages on the result, we checked whether there were any characteristic features of slow activity changes for episodes across different sleep stages.

For this, we used two variants of linear regression with fixed effects:

1) "Interaction" model. The formula for linear regression had the form:

power ∼ C(Epoch) * C(sleep_stage) + C(Cat_ID)

The "*" operator expands to a sum of main effects and pairwise interactions, so the formula effectively takes the form:

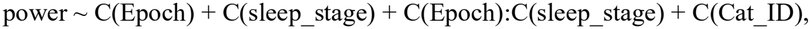

where the colon ":" denotes all pairwise products of levels (categories) of two factors - intervals of the analysis and sleep stages. REM was chosen as the reference sleep stage for this analysis.

The coefficients for C(Epoch) describe the change in power spectrum during a specific period around apnea (before, during, or after) relative to the background within the reference sleep stage.

The interaction coefficients show how much the effect of a given interval of analysis in a particular sleep stage differs from the effect of the same interval in REM (the reference stage).

The net effect of the apnea interval for REM equals the main effect of the period: β_epoch; for an arbitrary sleep stage, it is computed as a linear combination of coefficients: β_epoch + β_epoch:stage.

Thus, the "interactions" allow assessing whether spectral power changes differ between REM and the other sleep stages, whereas the net effects show whether there is a significant power shift relative to the background within each stage for each apnea period.

2) "Fixed sleep stage without interaction" model.

The following model tests the hypothesis that sleep stage does not influence the changes accompanying apnea (i.e., that there is no interaction):

power ∼ C(Epoch) + C(sleep_stage) + C(Cat_ID)

This model does not account for interactions and assumes that the effect of each apnea interval relative to the background is the same for all sleep stages.

The coefficients for C(Epoch) give a single value of magnitude of the power change for the apnea interval relative to the background. C(sleep_stage) accounts for the mean power differences between stages across all intervals.

In both models, the cat identifier was included as a fixed effect, controlling for differences between animals. Standard errors of the coefficients were estimated using the cluster-robust covariance matrix with clustering by apnea episodes. The obtained p-values were corrected for multiple comparisons using the Benjamini-Hochberg method (q< 0.05). However, to avoid excessively conservative estimates, the FDR correction was applied separately for each of the five frequency bands. Within each band, the correction was applied to all comparisons (by periods and sleep stages).

## RESULTS

We recorded 81 episodes of central sleep apnea (cat 1 - 13 apnea episodes, cat 2 - 68 episodes). Cat 1 provided data from 58 hippocampal neurons from its right hippocampus, cat 2 yielded 189 neurons from both the right and left hippocampi. Detailed information on the collected data is shown in Table 1.

**Table 1.** Summary of the recorded apnea episodes and neuronal activity.

| Cat № | Recording sessions | Apneas | Single units |  |  | Multiunit activity |  |  |
|  |  |  | Right | Left | Total | Right | Left | Total |
|---|---|---|---|---|---|---|---|---|
| Cat 1 | 6 | 13 | 58 | 0 | 58 | 15 | 0 | 15 |
| Cat 2 | 13 | 68 | 85 | 104 | 189 | 15 | 20 | 35 |
| Total | 19 | 81 | 143 | 104 | 247 | 30 | 20 | 0 |

### 1. Apnea episodes

It is currently unknown whether some features of apnea episodes or the events that accompany apnea can provide information regarding its origin or its physiological effects. One feature noted by previous studies (Mendelson et al., 1988; Poe et al., 1996) was deep sighing immediately before the episode, and the other was body movement preceding the episode (McGinty et al., 1979). We decided to note these features to see whether hippocampal activity differed between episodes accompanied by such events versus episodes without them. The other potential modifiers are apnea duration and breathing rate after the episode. We classified our data according to these characteristics (Table 2.). However, no particular pattern of hippocampal changes was associated with these features, possibly due to a relatively small statistical power preventing generalization on their basis. Mean apnea duration for cat 1 was equal to 4.5 s (3 to 6 seconds range), cat 2 - 8.8 s (5 to 15 s range).

**Table 2.** The association between apnea episodes and respiratory events surrounding the episode of apnea.

| Cat № | Sigh/movement before apnea |  |  |  | Respiratory rate abnormalities before apnea |  |  | Respiratory rate abnormalities after apnea |  |  |
|  | Move | Sigh | Move+ Sigh | None | Faster | Irregular | None | Slower | Faster | None |
|---|---|---|---|---|---|---|---|---|---|---|
| Cat 1 | 5 (38.5%) | 3 (23%) | 0 | 5 (38.5%) | 1 (8%) | 4 (31%) | 8 (61%) | 4 (31%) | 4 (31%) | 5 (38%) |
| Cat 2 | 13 (19%) | 22 (32%) | 16 (23%) | 17 (25%) | 11 (16%) | 7 (10%) | 50 (74%) | 15 (22%) | 16 (23%) | 37 (54%) |
| Total | 18 (22%) | 25 (31%) | 16 (20%) | 22 (27%) | 12 (15%) | 11 (13%) | 58 (72%) | 19 (23%) | 20 (25%) | 42 (52%) |

### 2. Relationship between apnea and sleep phase/depth

Sleep staging revealed that most apnea episodes occurred during the transitional sleep stage - 51 cases, of which 31 episodes were observed during a transition from deeper to lighter sleep (downward slope of the delta power) and 20 during an increase in sleep depth (upward slope of the delta power). Of these, 12 episodes were accompanied by a complete change of sleep phase (transition from deep SWS to REM, or vice versa). Central apnea predominantly arose in the middle of the transition between sleep stages/phases, whether it is deepening of sleep (upward transition of the delta power, Fig. 5D) or sleep becoming lighter (downward transition, Fig. 5C).

Twenty-one apnea episodes were recorded during REM sleep and 9 during SWS, of which only 3 breathing cessations were observed in deep SWS, and the remaining episodes occurred during superficial but stable SWS. Table 3 summarises these findings.

**Table 3.** The distribution of apnea episodes beteween sleep states and phases.

| Cat № | Sleep stage |  |  |  |
|  | SWS | REM | Transition to deeper sleep: REM - SWS | Transition to lighter sleep: SWS-REM |
|---|---|---|---|---|
| Cat 1 | 1<br>(8%) | 2<br>(15%) | 3<br>(23%) | 7<br>(54%) |
| Cat 2 | 8<br>(12%) | 19<br>(28%) | 17<br>(25%) | 24<br>(35%) |
| Total | 9 | 21 | 20 | 31 |
|  | (11%) | (26%) | (25%) | (38%) |

### 3. Hippocampal neuronal activity associated with central apnea episodes

For each individual neuron and multi-neuronal activity group, we assessed the presence of changes in spike rate for each central apnea episode, comparing the firing rates of that neuron before, during, and after the apnea episode with the background activity. The electrodes were repositioned for every recording session by at least 200 µm, or a new electrode pair was placed if the coordinates of the electrode tips reached the ventral borders of the hippocampus; therefore, each recording session contained data from a unique group of neurons, providing 7-11 cells per session, while a session could have 1 to 8 apnea episodes in it. Figure 7 provides an overview of the data structure.

**Figure 7.**
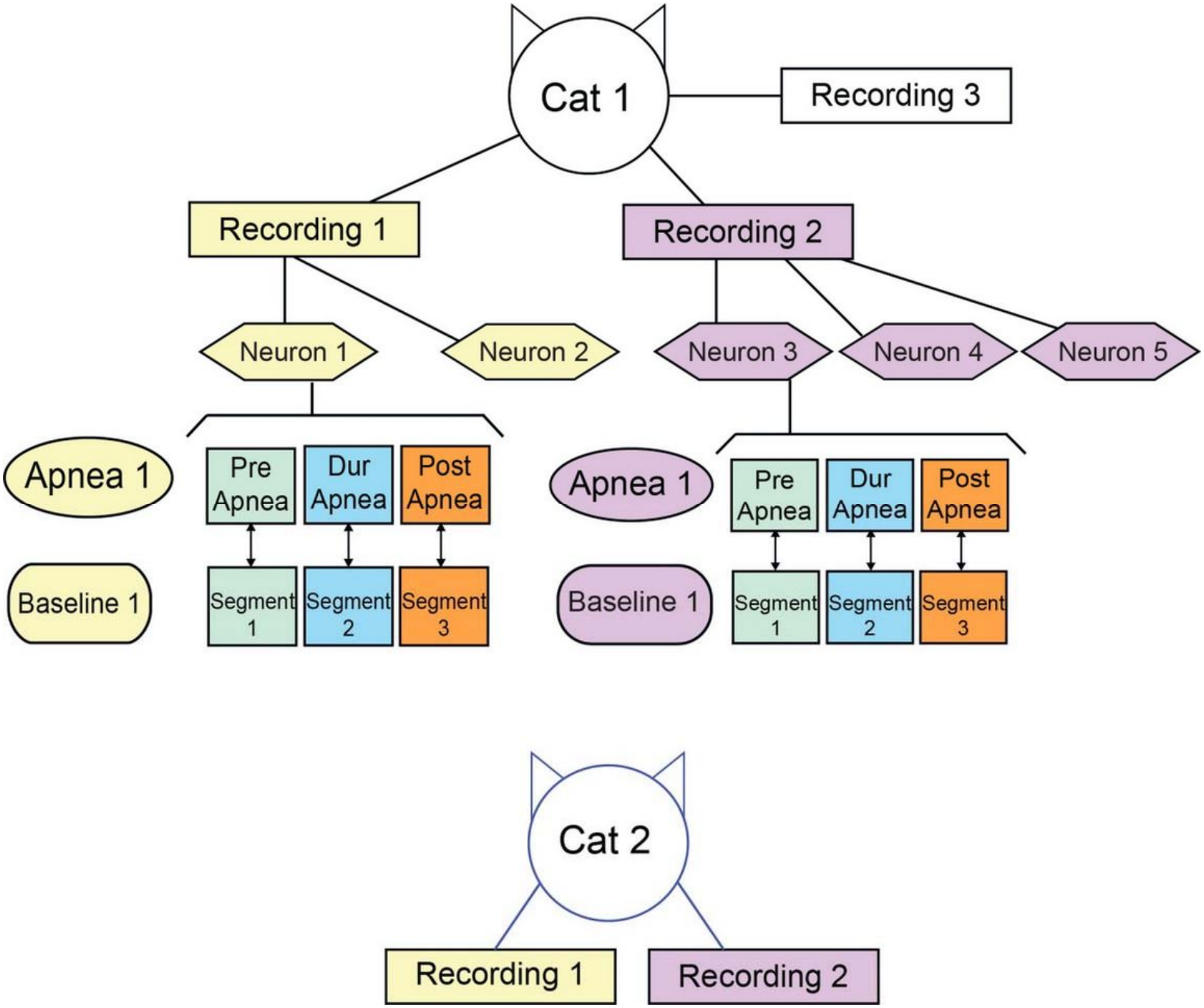
Schematic representation of the data structure. Recordings were obtained from two cats. Each recording session contained 7-11 individual neurons per recording site, e.g., from one hemisphere and included one to eight apnea episodes. The recording segment containing an apnea episode was divided, relative to the moment of breathing cessation, into three fragments, each equal in duration to the apnea episode. Each baseline period was divided in the same way into three consecutive segments. Neuronal activity in the three apnea fragments was then compared pairwise with the activity in the corresponding baseline segments.

Neuronal activity was recorded from both the left and right hippocampi in one cat (Cat 2); data from the second animal were obtained only from the right hippocampus. There are no reports in the literature on lateralization of the feline hippocampus in relation to breathing, while information obtained from rodent studies is inconsistent (Jordan, 2020; Martin et al., 2019). However, preliminary LFP analysis (see below) revealed potential differences between the hemispheres of one cat; therefore, we assessed neuronal activity in the right and left hippocampi separately, to maximaze the information extracted from the rare set of data rather than to provide a definitive conclusion on the matter.

Given the above described considerations, we attempted two approaches to summarizing and grouping the obtained data:

### 1) Assessment of spike rate changes within each neuron-apnea pair

Because our study involved no averaging during neuronal-activity processing, each neuron-apnea pair could be treated as a single measurement, followed by correction for multiple comparisons. This approach allows to attempt generalization regarding neuronal behavior based on the number of neuron-apnea pairs in which firing frequency changes were significant (FDR q < 0.05). This approach yields a high number of replicates (more than 1,000 neuron-apnea pairs), requires no generalization rules, and allows identification of the individual response of a neuron to a specific apnea episode and assessment of the contribution of breathing cessation characteristics.

### 2) Classification of neuronal responses by the type of activity changes accompanying apnea episodes

We assigned neurons to one of four categories: (i) significantly increasing FF at a given subsection of apnea episode (before, during, or after); (ii) significantly decreasing FF; (iii) mixed response (a neuron was classified as having a mixed response when it showed significant FF increases during some apnea events and significant FF decreases during others, with neither direction meeting the criterion for a consistent response); (iv) no significant FF changes. This approach substantially reduced the data volume (down to 247 single cells and 50 multi-neuronal activity groups) but allowed generalization of the patterns of neuronal responses to apnea episodes.

The results are presented as counts/percentages of the total number of neuron-apnea pairs, and the assessment of each cell’s response type will also be provided.

#### 3.1. Population analysis of neuronal activity

Analysis of neuronal activity (n = 247) revealed a significantly larger number of cells responding to apnea compared to within-background variations. Only 5 neurons (2%) demonstrated significant changes occurring within the background, whereas 87 (35.2%) of cells significantly changed their activity in association with the apnea (when before, during, and after apnea segments were compared to the corresponding background segments, McNemar test, p < 0.001). Multi-neuronal activity (n = 50 clusters) also demonstrated more significant changes for the apnea vs background comparison — 30 multiunit groups (60%) changed FF in association with the apnea, while no changes were detected within the corresponding background episodes (McNemar test, p < 0.001). 42 of 81 apnea episodes had a second matching control period, and analysis for the second control demonstrated similar response differences: 56 neurons (out of 198, 28.3%) significantly changed their activity when comparing apnea to the background, whereas only 6 neurons (out of 198, 3%) demonstrated significant changes in within-background comparisons (McNemar test, p < 0.001). A similar effect was observed for multi-neuronal activity - 16 cell groups (out of 40, 40%) had changes for the apnea-background comparison vs 6 (15%) for within-background comparison, but the difference in proportions was marginal (McNemar p = 0.053).

These results indicate that a substantial proportion of single neurons demonstrate activity modulations specific to apnea episodes compared to background, which cannot be explained by spontaneous fluctuations in cell firing.

#### 3.2. Changes in neuronal firing during apnea periods compared with background

To classify neurons by the presence and type of response to central apnea episodes, we applied a binomial test analogous to the one described above. That is, for each combination of neuron-interval (before, during, after apnea), we independently assessed the number of apnea episodes in which a particular cell changed activity. We then counted the number of cells significantly increasing activity, significantly decreasing activity, and cells exhibiting mixed responses. These results are presented in Table 4.

**Table 4.**
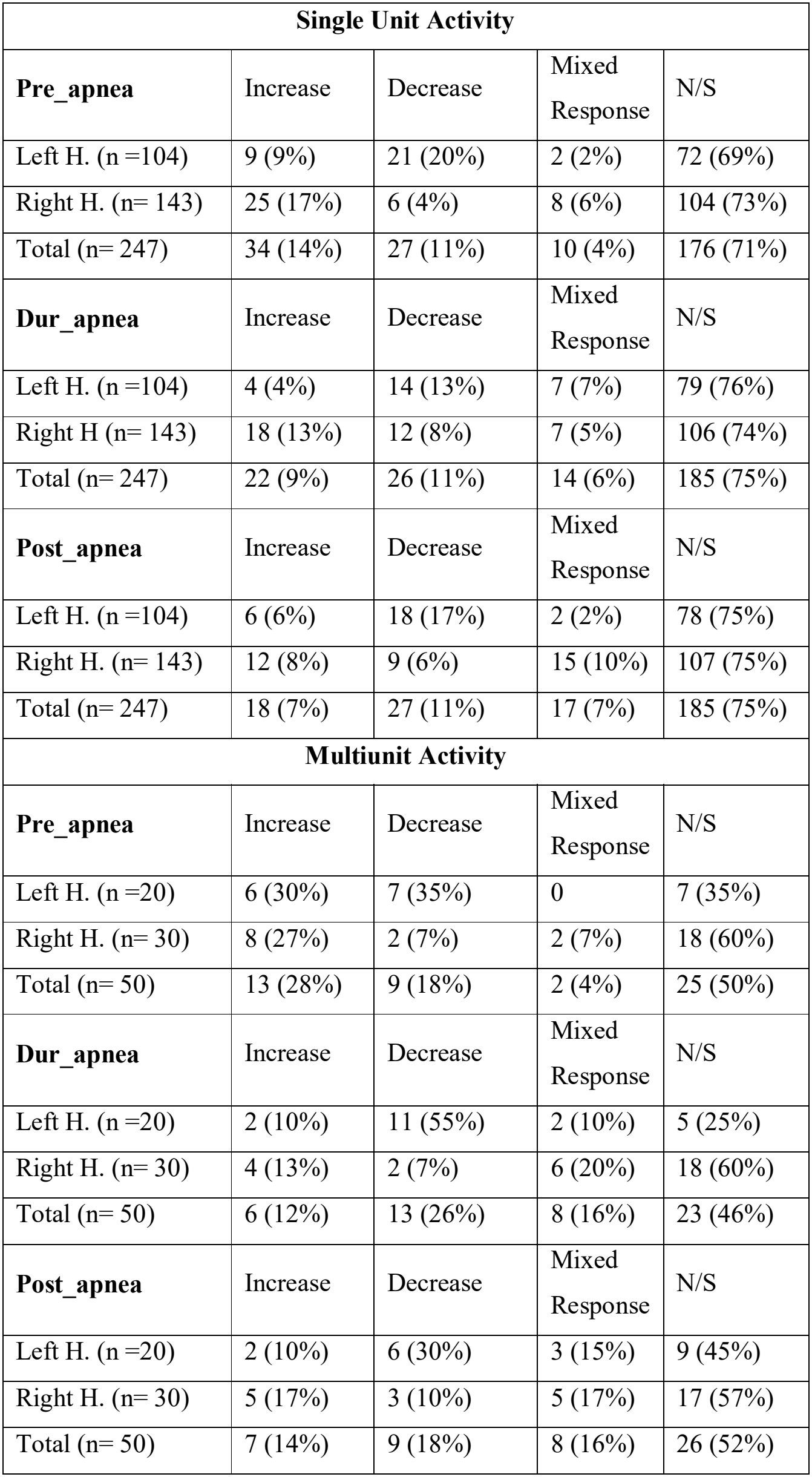
Neuronal activity in association with central sleep apnea and the three parts of its development: immediately before the cessation of breathing (Pre_apnea), during the absence of breathing (Dur_apnea) and immediately after breathing was restored (Post_apnea).

Most of hippocampal activity changes preceded apnea episodes - 29% of neurons in both hemispheres significantly changed their activity in either direction. We observed that right hippocampal neurons more often increased activity while left hippocampal neurons more often decreased it before apnea. A similar proportion of cells in both hemispheres changed their activity during or after apnea episodes (25%), with the same tendency preserved: left hippocampal neurons decreased activity, while right hippocampal neurons increased it, with the larger proportion of decreated activity across both these intervals. However, after apnea the largest number of neurons responded in a mixed manner, i.e., increasing FF in some episodes and decreasing FF in the others, while before apnea most cells preserved consistency of the response trend. Thus, the period immediately before cessation of breathing was characterised by stereotypical changes of cell activity, while responses could be more variable after the apnea.

Multi-neuronal activity demonstrated less pronounced differences in the direction of cell-group responses between the right and left hemispheres. Cell groups in both hemispheres were predominantly activated before apnea. However, the largest response was observed during the breathing cessation period itself (54% of multiunit groups significantly changed their activity), and most cells decreased activity (with the main contribution coming from the left hippocampus of cat 2). However, mixed responses was also observed for the interval preceding cessation of breathig. After the episode, group responses were evenly distributed between the three types, regardless of hemisphere. Thus, multi-neuronal activity demonstrates significant changes during the breathing cessation period, which may occur due to specific synchronization of activity during the absence of breathing.

The outcomes of comparisons of FF activity in neuron-apnea pair combinations are presented in Table 5.

**Table 5.** The numbers of neuron-apnea pair combinations that demonstrated significant differences in their activity in association with central sleep apnea: immediately before the cessation of breathing (Pre_apnea), during the absence of breathing (Dur_apnea) and immediately after the breathing is restored (Post_apnea).

| **Single Unit Activity** |  |  |  |
| **Pre_apnea** | Increase | Decrease | N/S |
|---|---|---|---|
| Left H. (n =566) | 68 (12%) | 124 (22%) | 374 (66%) |
| Right H. (n= 563) | 156 (27%) | 54 (9%) | 353 (62%) |
| Total (n= 1129) | 224 (20%) | 178 (16%) | 727 (64%) |
| **Dur_apnea** | Increase | Decrease | N/S |
| Left H. (n =569) | 67 (12%) | 97 (17%) | 405 (71%) |
| Right H. (n= 564) | 90 (16%) | 90 (16%) | 384 (67%) |
| Total (n= 1133) | 157 (14%) | 187 (16%) | 789 (69%) |
| **Post_apnea** | Increase | Decrease | N/S |
| Left H. (n =569) | 66 (12%) | 92 (16%) | 411 (72%) |
| Right H. (n= 562) | 105 (18%) | 90 (16%) | 367 (64%) |
| Total (n= 1131) | 171 (15%) | 182 (16%) | 778 (68%) |
| **Multiunit Activity** |  |  |  |
| **Pre_apnea** | Increase | Decrease | N/S |
| Left H. (n =117) | 33 (28%) | 31 (26%) | 53 (45%) |
| Right H. (n= 116) | 41 (35%) | 17 (15%) | 58 (50%) |
| Total (n= 233) | 74 (32%) | 48 (21%) | 112 (48%) |
| **Dur_apnea** | Increase | Decrease | N/S |
| Left H. (n =117) | 25 (21%) | 39 (33%) | 53 (45%) |
| Right H. (n= 116) | 27 (23%) | 23 (20%) | 66 (57%) |
| Total (n= 233) | 52 (22%) | 62 (27%) | 119 (51%) |
| **Post_apnea** | Increase | Decrease | N/S |
| Left H. (n =117) | 22 (19%) | 31 (26%) | 64 (55%) |
| Right H. (n= 116) | 36 (31%) | 22 (19%) | 58 (50%) |
| Total (n= 233) | 58 (25%) | 53 (23%) | 122 (52%) |

We observed similar effect with this approach to response categorization: before apnea neurons mostly decreased FF in the left hippocampus and mostly increased FF in the right hippocampus. During apnea cells of the left hippocampus mostly decreased FF, while cells of the right hippocampus demonstrated both types of changes. After the episode cells demonstrated nearly equal number of FF decrease and increase responses regardless of the hemisphere. Multiunit activity did not have preferences for either response type between two hemispheres, increasing activity before apnea, decreasing it during apnea and mostly maintaining diminished FF after the episode.

Table 6 demonstrates that single-episode analysis revealed the prevalence of cases of response changes occurring for each of the three segments of an apnea episode, with a smaller number of cells demonstrating activity alteration for only one sub-section of the episode. Responding neurons thus tended to engage the apnea episode as a whole once recruited, rather than being restricted to a single period.

**Table 6.** Consistency and specificity of the neuronal responses to apnea.

| Responses by period of apnea | Baseline 1 |  |
|  | Single units<br>(n = 247) | Multiunit<br>(n = 50) |
|---|---|---|
| Pre_apnea Only | 16<br>(6.4%) | 4<br>(8%) |
| Dur_apnea Only | 14<br>(5.7%) | 3<br>(6%) |
| Post_apnea Only | 12<br>(4.9%) | 1<br>(2%) |
| Nonspecific response (change of activity during the three apnea periods) | 31<br>(12.6%) | 16 (32%) |
| Responses in exactly two of the three apnea periods (pre -during / pre-post / during-post). | 30<br>(12.1%) | 10<br>(20%) |
| Not responding | 144<br>(58.3%) | 16 (32%) |

### 4. LFP and epidural EEG activity associated with apnea episodes

Ordinary least-squares regression with cluster-robust standard errors followed by Benjamini-Hochberg correction for multiple comparisons was applied to analyse these data (q < 0.05; see Methods). The resulting difference coefficients (β) indicated the magnitude and direction of the changes in spectral power in each frequency band during the apnea-related intervals relative to baseline background intervals. These coefficients were converted into percentage changes in spectral power = 100×β/P_baseline_, where P_baseline_ is the mean power in the control (baseline) epoch for the corresponding frequency band.

The heat maps below (Fig. 8, 9 and 10) show these differences in spectral power for each of the intervals of apnea episode (before, during, and after apnea) relative to baseline.

**Figure 8.**
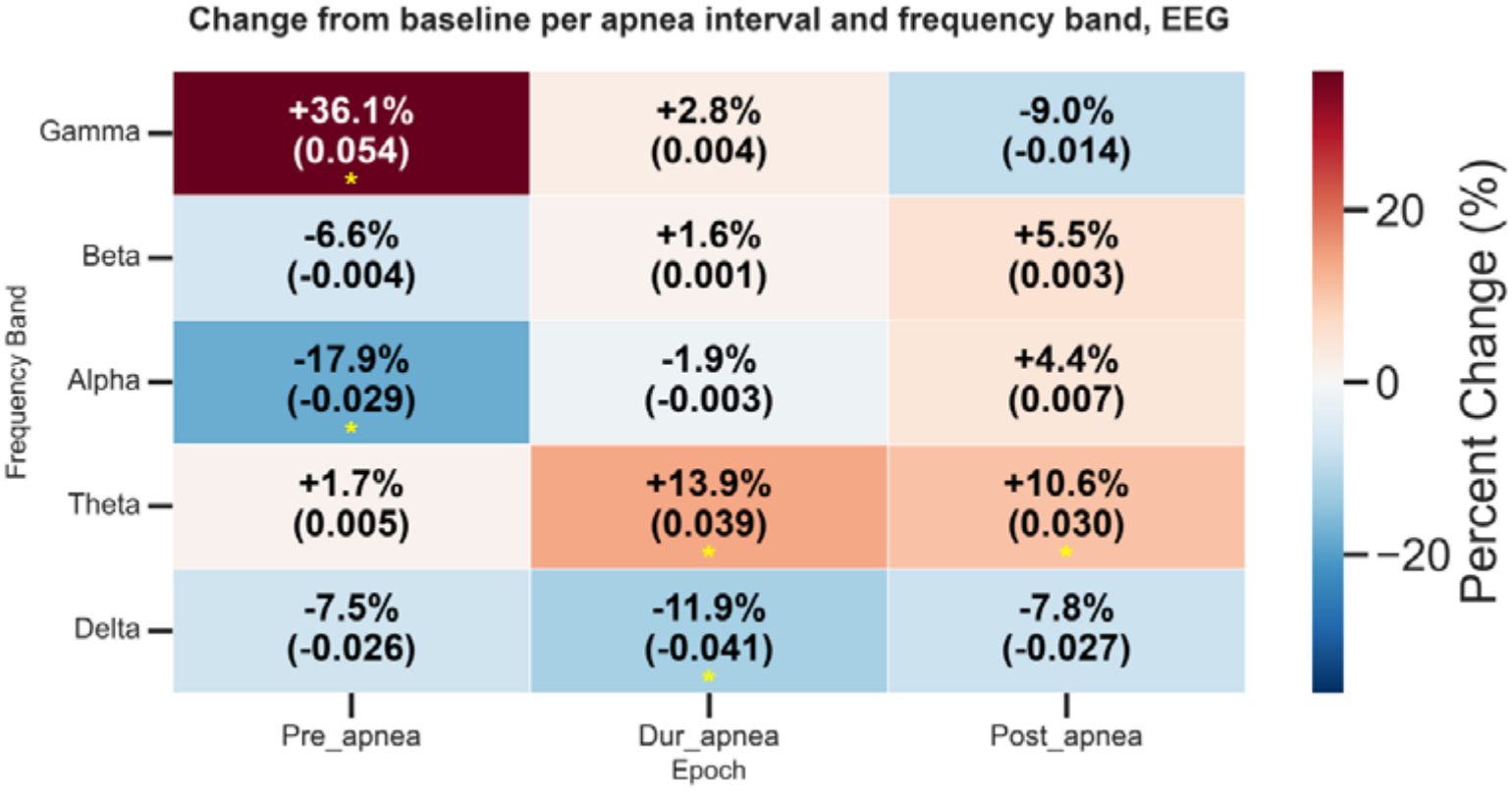
Heat map showing differences in spectral power of the epidural EEG across five frequency bands in three apnea periods—before, during, and after the cessation of breathing—compared to three consecutive state-matching baseline segments. Red indicates increased power spectral density compared to baseline; blue highlights the descrease of power spectral density compared to baseline. Asterisks mark statistically significant differences after FDR (q<0.05).

**Figure 9.**
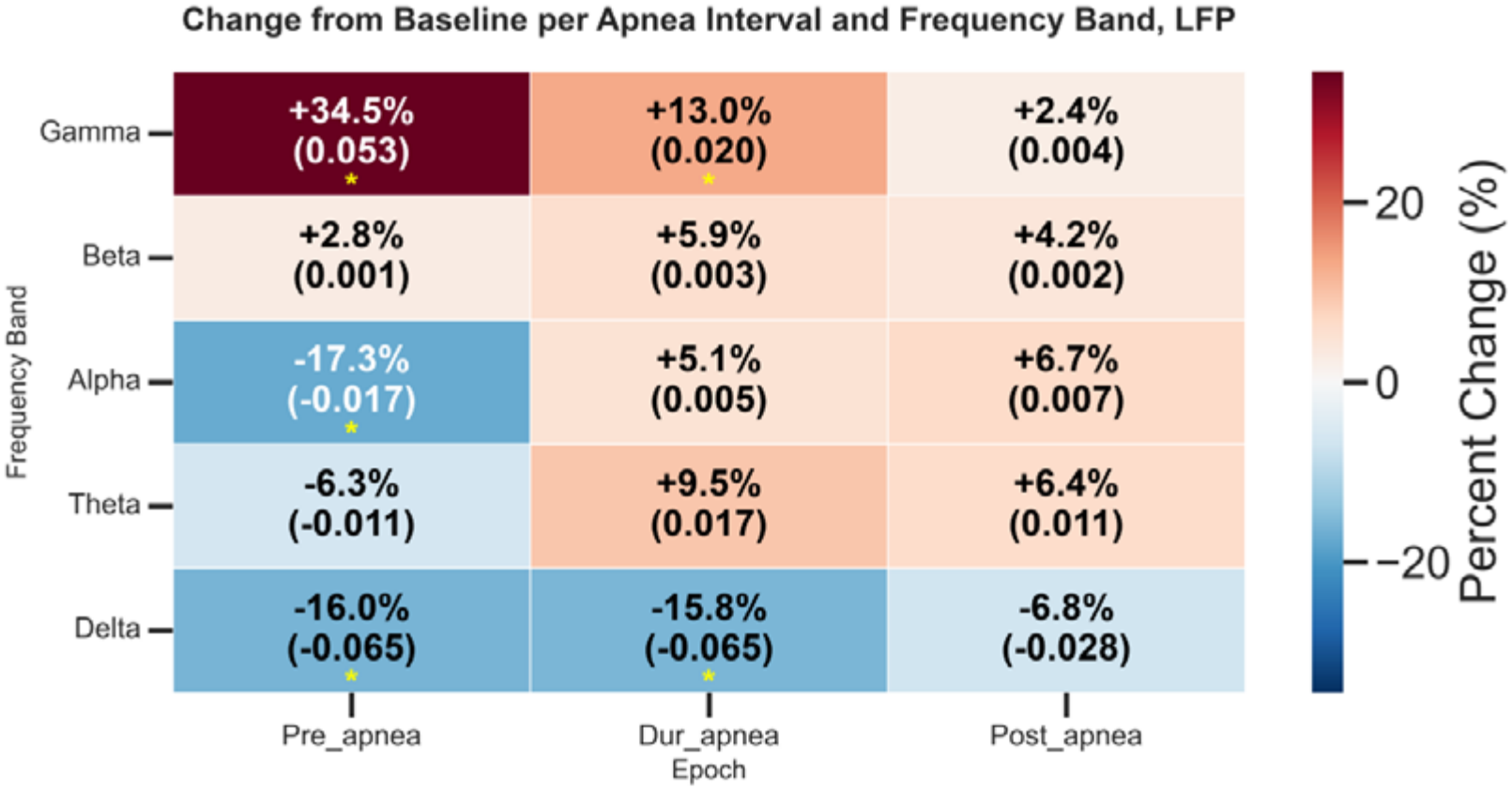
Heat map showing differences in the spectral power of hippocampal LFP, (combined for two hemispheres) across five frequency bands during three apnea periods—before, during, and after the cessation of breathing—compared to three consecutive state-matching baseline segments. Red indicates increased power spectral density comparedto baseline; blue highlights the decrease of power spectral density compared to baseline. Asterisks mark statistically significant differences after FDR correction (q<0.05).

**Figure 10.**
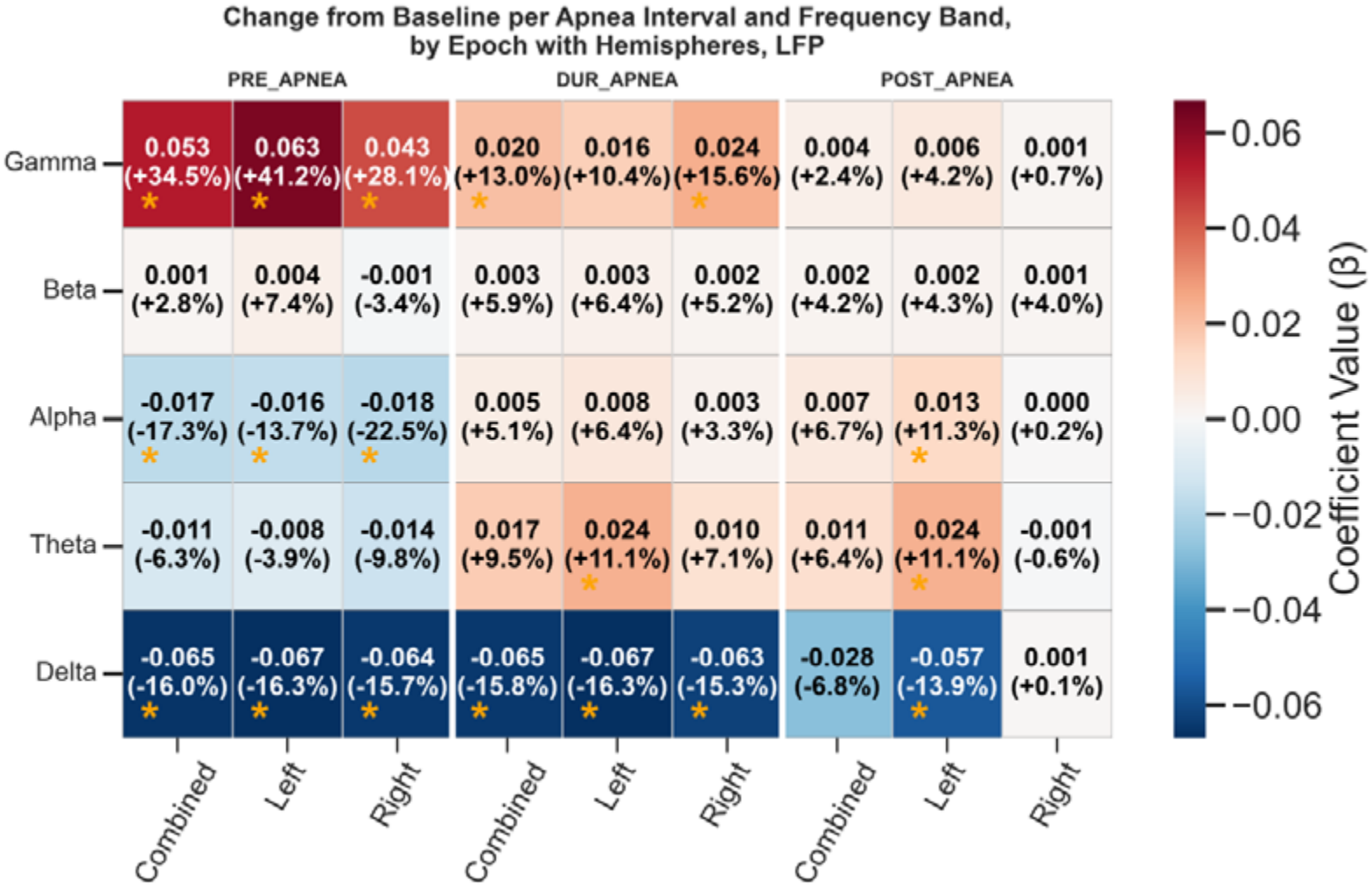
Heat map showing differences in the power of hippocampal LFP spectral densities, accounting for hemispheric separation (inclusion of hemispheric lateralization factors in the regression model). Data are presented for five frequency bands during in three apnea periods—before, during, and after the cessation of breathing—compared to three consecutive state-matching baseline segments. Red indicates increased power spectral density compared to baseline; blue highlights the descrease of power spectral density compared to baseline. Asterisks mark statistically significant differences after FDR correction (q<0.05).

The most pronounced EEG change associated with apnea was the increase in gamma-band power and a simultaneous decrease in alpha-band power *before* cessation of breathing. Similar spectral changes, namely, increased high-frequency gamma activity, have been observed in patients with obstructive sleep apnea. However, these changes occurred during cessation of breathing itself (Pitkänen et al., 2022), suggesting that the process observed in our study may involve a central mechanism leading to the apnea or initiating it rather than simply hypoxia-induced changes. No data are currently available on a reduction in alpha power in the context of respiration.

During cessation of breathing, delta-band power decreased and theta-band power increased relative to baseline. After breathing was resumed, theta-band power also remained higher than baseline. This activity may represent a trigger for the resumption of breathing, as earlier suggested by Poe et al. (1996) who described similar changes within 3-4 and 5-6 Hz frequency ranges during deep inspiration and immediately before breathing onset following apnea.

Prior to apnea onset, LFP alpha-band power decreased significantly and gamma-band power increases, these changes qualitatively mirrored those observed in the EEG and occurred regardless of the regression model used (see Methods for details). However, the hippocampus also showed a significant decrease in delta-band power before apnea. During apnea, theta-band power increased significantly in the EEG, while no significant change was detected in the hippocampus.

To test whether these patterns significantly differ between EEG recorded epidurally and representing mostly cortical activity and LFP recorded locally from the hippocampal bipolar electrodes, we fitted a model with an interaction between the recording type (EEG or LFP) and apnea period.

The test yielded raw p-values of 0.0123 for the delta band before apnea and 0.0479 for the theta band during apnea, which did not survive correction for multiple comparisons (q = 0.185 and q = 0.245, respectively). Therefore, with the current sample size, we cannot conclude that the hippocampus and global EEG are differently associated with apnea. The apparent differences in whether delta- and theta-band power significantly (in apnea compared to baseline period) changed powers in delta and theta bands between EEG and hippocampal LFP should therefore be interpreted as preliminary and as requiring confirmation in a larger sample.

To test for the effects of lateralization of hippocampal activity, the hemisphere factor (Left/Right) was included in the linear regression formula for comparing the effects to the state-matching background (see Figure 9 and the first columns of each subdivision of an apnea episode of Figure 10). When hemisphere was taken into account, the changes observed prior to apnea matched the results obtained without accounting for hemisphere. During apnea, changes in the theta band power were significantly higher; changes in the right hemisphere were similar to those calculated for the combined hippocampi. Following the cessation of breathing, delta band power was significantly lower and alpha- and theta- band power were higher than baseline without respiratory disruption in the left hemisphere. However, it is noteworthy that data for the left hemisphere were obtained from one cat only.

We further examined whether the hippocampal response to apnea differs significantly between hemispheres when compared within the sub-divisions of apnea. The hemisphere interaction test revealed only one significant difference that survived correction for multiple comparisons: the decrease in delta-band power after apnea was significantly larger in the left hippocampus (q = 0.033) than in the right.

### 5. Sleep stage dependency of spectral changes in EEG and hippocampal LFP

To determine whether the spectral changes accompanying apnea depended on the sleep stage when the episode occurred, we applied two types of regression models (see Methods). The obtained results were consistent across both models.

#### 5.1 EEG

After accounting for the sleep stage, spectral changes in the epidural EEG demonstrated significant and most pronounced increases in high-frequency (20-100 Hz) power (β = 0.067, +42%; β = 0.078, +63%; q < 0.05) and decreases in alpha-band power (β = −0.045, −24%, q < 0.001; β = −0.039, −22%, q < 0.01) before apneas occurring during REM sleep as well as for the transitions towards deeper SWS. Since only nine episodes were recorded during SWS itself, the analysis lacked sufficient statistical power to provide a reliable estimate of apnea-related changes in EEG activity in this stage. However, the tendency within SWS was towards an increase in high-frequency gamma-band power as well.

During cessation of breathing, delta-band power was significantly lower than baseline only for episodes occurring during the transition toward deeper SWS (β = −0.066, −18%, q < 0.01). During apnea episodes occurring in all types of transitional sleep stages, theta-band power was significantly higher (β = 0.041, +17%; β = 0.061, +20%; q< 0.05).

After apnea the only significant change was an increase in theta-band power (β = 0.037, +15%, q < 0.05) for episodes occurring during the transition toward lighter SWS.

Comparison of apnea-independent baseline periods belonging to different sleep stages revealed the expected differences. Delta-band power was highest during slow-wave sleep and was still significantly higher during the transition towards lighter sleep (from deeper to more superficial sleep) than during REM. Baseline beta- and gamma-band power was significantly lower during SWS than in REM. These differences were consistent with known sleep physiology and supported the use of stage-matched baseline periods. Theta- and alpha-band power was also significantly lower during the transition toward lighter sleep than during REM.These findings are illustrated by Figure 11.

**Figure 11.**
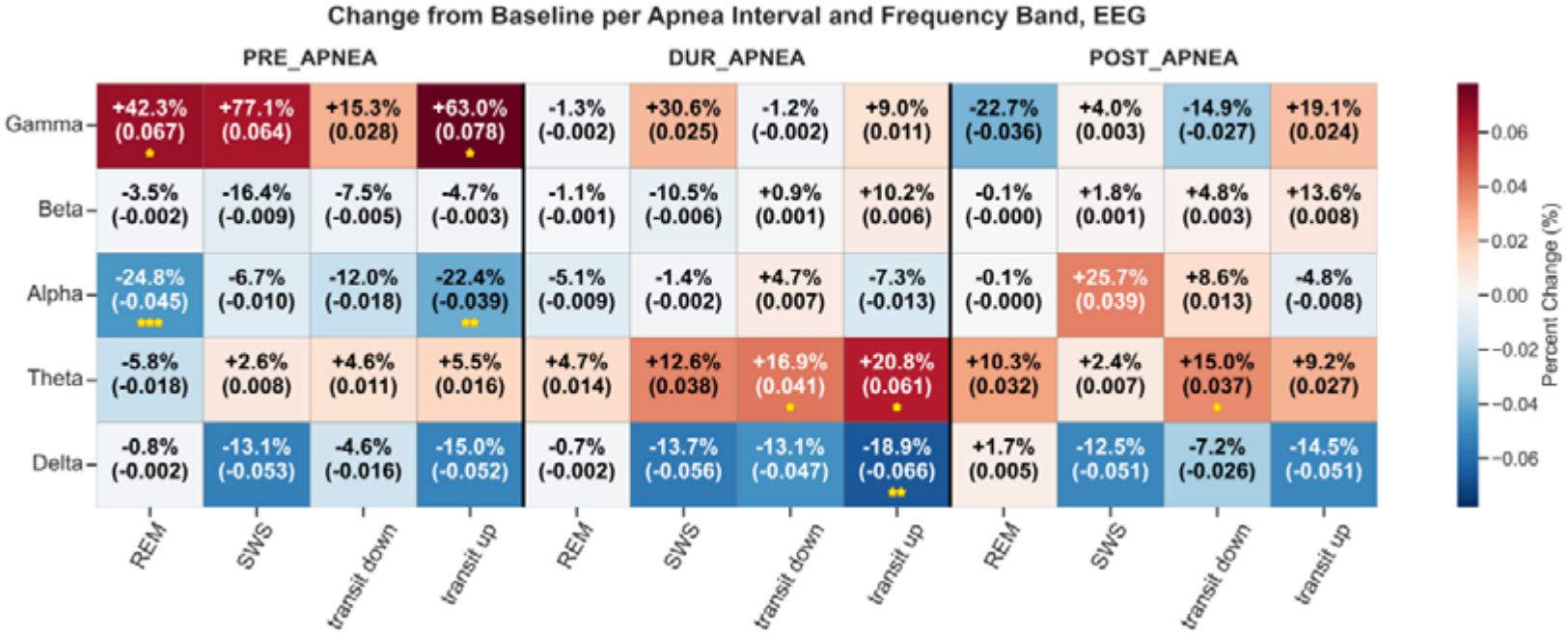
Heat map showing differences in the spectral power of the epidural EEG after accounting for the sleep stage. The data are presented for five frequency bands in three apnea periods—before, during, and after the cessation of breathing—compared to three consecutive state-matching baseline segments. Red indicates increased power spectral density compared to baseline; blue highlights the decrease of power spectral density compared to baseline. Asterisks mark statistically significant changes after FDR correction: * q< 0.05, ** q < 0.01, *** q < 0.001.

#### 5.2. LFP

When the model accounted for sleep stages, before apnea sub-segments showed significantly higher high-frequency gamma-band power compared to baseline for all sleep phases including both transitional states (REM β = 0.062, +38%, q < 0.001; slow sleep: β = 0.067, +51%, q < 0.001; downward transition: β = 0.046, +30%, q< 0.01; upward transition: β= 0.049, +30%, q < 0.05). Alpha-band power was significantly lower for episodes in REM (β = −0.038, −18%, q < 0.001) and during the upward transition (β = −0.021, −19%, q < 0.05). The decrease in theta-band power reached significance only for central apnea in REM (β = −0.031, −16%, q< 0.001) while significant delta power decrease (β = −0.061, −17%, q < 0.05) was observed also in REM, and only before cessation of breathing.

During cessation of breathing, the only significant change was lower delta-band power in episodes occurring during downward delta power transitions (towards lighter sleep) ( β = −0.082, −17%, q < 0.05) and in REM (β = −0.057, −16%, q < 0.05); in all other stages the direction and magnitude of the effect were similar but did not reach the significance threshold.

After apnea there were no significant changes in power spectral density. Figure 12 illustrates these results as a heat map.

**Figure 12.**
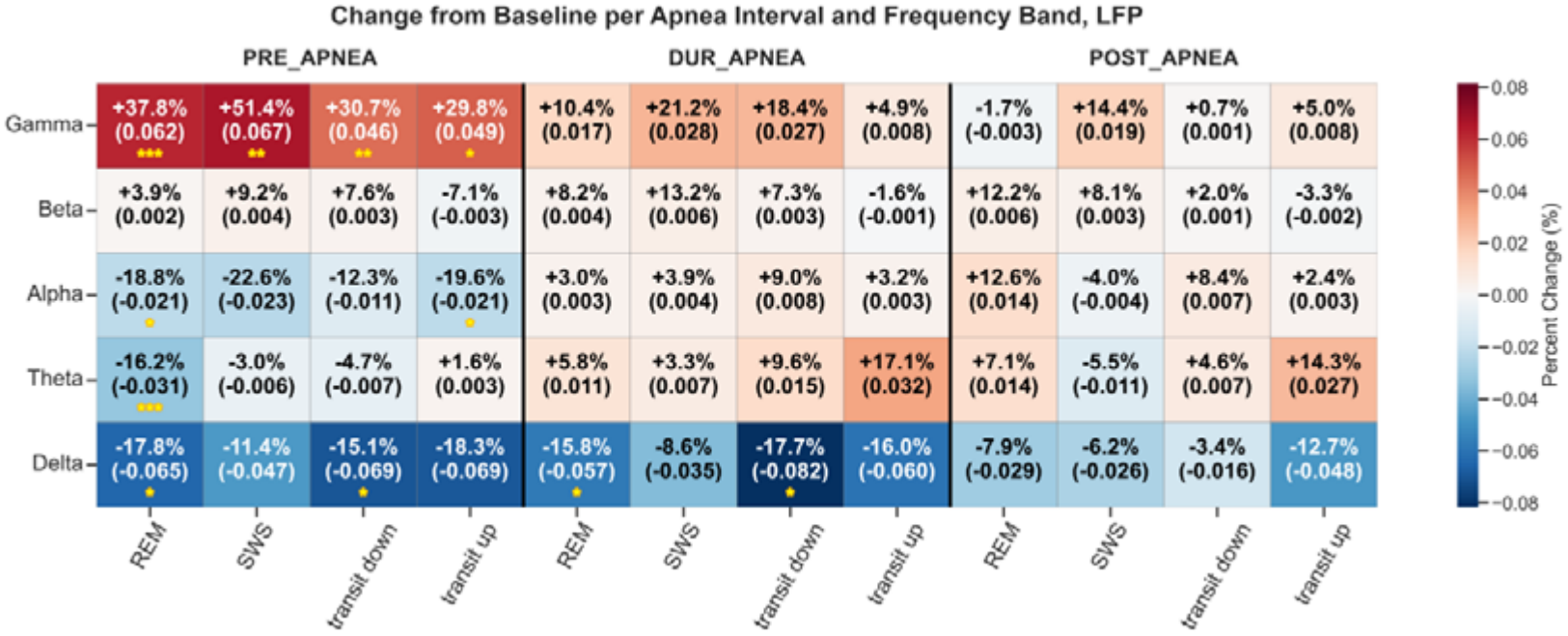
Heat map showing differences in the spectral power of LFP after accounting for the sleep stage. The data are presented for five frequency bands in three apnea periods—before, during, and after the cessation of breathing—compared to three consecutive state-matching baseline segments. Red indicates increased power spectral density compared to baseline; blue highlights the descrease of power spectral density compared to baseline. Asterisks mark statistically significant changes after FDR correction: * q < 0.05, ** q < 0.01, *** q < 0.001.

A summary of the results related to spectral changes organized by sub-sections of the apnea episodes is provided below.

The most consistent changes in both global EEG and hippocampal LFP preceded apnea, manifesting as a decrease in alpha power and an increase in gamma power. This result is especially important since it indicates that apnea can potentially be detected before the actual cessation of breathing.

The beta band showed the smallest apnea-related changes in both EEG and hippocampal LFPs.

The delta band is the only frequency band to demonstrate a specific response (significant decrease) after apnea for the left hemisphere compared with the right.

The subsequent interaction test addressed whether the magnitude of these effects differed between sleep phases/stages. Analysis of the interaction between apnea subsection and sleep stage revealed no significant differences for either EEG or hippocampal LFP, in any of the five frequency bands, after correction for multiple comparisons. Thus, we cannot conclude that sleep stage significantly affected apnea-related changes in either EEG or LFP, at least for the available sample size.

## DISCUSSION

We analysed hippocampal activity during spontaneously occurring central sleep apnea in two healthy cats over multiple sleep-wake cycles. Notably, since we analysed only the episodes with a substantial interval of normal sleep between them (over 5 minutes), the obtained results are not likely to be related to changes in O2 blood saturation.

Previous data on hippocampal neuronal activity associated with episodes of central apnea are virtually absent. It is known that pre- and postictal central apneas are common for patients with focal epilepsy, particularly with a temporal lobe focus (Lacuey et al., 2018). Moreover, this phenomenon is not observed in people with generalized seizures, which further supports the role of limbic structures affected in temporal focal epilepsy - such as the hippocampus and amygdala - in the generation of apnea (Lacuey et al., 2017). Some authors consider central apnea to be a primary cause of sudden death in epilepsy (Schuele et al., 2011). There are also a few studies with contradictory results regarding which region’s stimulation - amygdala (Nobis, 2018) or hippocampus (Lacuey, 2017) - leads to the onset of apnea in such patients. Our study conducted in healthy animal provides novel information regarding potential involvement of the hippocampus in this process.

The distribution of apnea episodes across different states within sleep was clearly skewed towards transitional states (51 episodes out of 81), REM contributing 21 more and SWS just 9 episodes. Animal studies have also demonstrated a predisposition to REM/active sleep but noted that apnea could potentially occur at any of sleep states (McGinty et al., 1979; Mendelson et al., 1988). Apneas have similarly been reported across sleep states in normal kittens, with their highest density during state transitions and frequently preceded by augmented breaths or body movements (McGinty et al., 1979). In humans, by contrast, central apneas occur predominantly around sleep onset and during light NREM sleep and are generally uncommon during REM sleep; the relatively high proportion of REM events in the present study may therefore reflect species-specific features of feline sleep and respiratory regulation, including shorter REM episodes, resulting in more data for this type of transition comparing to humans (Badr and Javaheri, 2019; Javaheri and Badr, 2023). However, we did not observe a specific link between transitioning toward ligher sleep, in our study both types of transitions were associated with apnea episodes. Thus, we cannot conclude that apneas are always strongly associated with awakening or increased arousal, as previously suggested (Javaheri and Badr, 2023). This distribution suggests that transient reorganization of respiratory, autonomic, and arousal networks may be more important than the direction of the transition itself.

We aimed to study whether hippocampal neuronal and network dynamics preceded, accompanied, or followed the cessation of respiratory effort, and whether these dynamics were dependent on sleep state. The most important finding in that regard was the pronounced and widespread changes of activity of single cells before cessation of breathing (29%). This effect was also the most consistent within the same neuron across multiple apnea episodes, namely, cells mostly retained the same type of response (excitatory or inhibitory) every time before apnea. We observed a tendency for left-hippocampal neurons to decrease activity and right-hippocampal neurons to increase their activity before apnea, however, the left hemisphere was sampled from a single animal only, therefore we report this only as a hypothesis for future studies.

A roughly equal proportion of cells changed their firing during and after cessation of breathing combined. However, 31 (12.6%) of these cells simply maintained changes already occurring before the onset of breathing cessation. Cells of the left hippocampus mostly retained the same type of activity modulation while cells recorded from the right hippocampus had mixed effects, and could have significant diferences of opposite polarity at different sub-sections of the apnea progression. We therefore conclude that hippocampal cells do not just respond to the apnea as a cessation of breathing, but are involved in the processes reflecting triggering the apnea episode, as suggested before (Poe et al. 1996; Lacuey et al., 2017; Limanskaya et al., 2020). The nature of this involvement cannot be deciphered from our data and requires future studies. However, the finding itself is potentially valuable for apnea prediction approaches based on the activity of simultaneously sampled hippocampal cells.

Analysis of multiunit activity revealed that 54% of recording sites changed activity during the apnea, most of them decreasing their firing, while only 24% changed activity before the episode, with substantially less consistency between individual responses to single episodes of apnea compared with the consistency of single-cell responses. Also, 32% (16) of multiunit activity sites were not specific to a single apnea subdivision and changed activity before, during and after breathing cessation.

The most notable difference between activity changes measured for single-cell vs multiunit responses was a pronounced increase in response probablility within the apnea itself for the multiunit responses, that can reflect neuronal sinchronization by the event. However, response consistency was better for individual cells. Thus, it seems that single-cell activities analysed separately and generalised only afterwards may potentially allow reliable detection of the upcoming cessation of breathing.

LFP and EEG analyses both revealed significant increase in broadband gamma power and desrease in the alpha power before the onset of breathing cessation, providing additional evidence for hippocampal involvement in preparation for or triggering of apnea, and indicating that mostly cortical activity represented by EEG can also be potentially sensitive to the processes happening before the apnea. LFP responses were, however, more sensitive in the delta range, where power was decreased within that interval as well. Theta power changed significantly only during the apnea itself and after that (only for EEG), while beta frequencies were not sensitive to apnea. These results are to some extent consistent with the effects of mild arowsal in cats, where desynchronization of alpha and theta and increase of the gamma power were earlier described (Howe and Sterman, 1972; Destexhe et al., 1999).

The different temporal profiles of single-neuron, multiunit, and field-potential activity may reflect successive levels of network organization. Single-neuron changes were most common before apnea and showed heterogeneous, hemisphere-dependent directions, whereas multiunit activity changed most consistently during respiratory arrest and was predominantly reduced. This pattern could indicate that a selective and heterogeneous neuronal precursor develops before apnea and is followed by broader suppression of local population output during the respiratory pause. LFPs and epidural EEG reflect summed synaptic and transmembrane currents over different spatial scales and therefore need not parallel the firing rates of individual neurons (Einevoll et al., 2013). The pre-apneic increase in broad gamma (20-100-Hz) power accompanied by reduced alpha and delta power is compatible with an activated or desynchronized brain state. In cats, activated states are characterized by reduced slow rhythmic activity and increased fast cortical activity, and brief periods of fast oscillations can also occur within slow-wave sleep (Howe and Sterman, 1972; Destexhe et al., 1999). The present spectral changes may therefore identify a brief transitional microstate preceding apnea rather than a conventional awakening. The post-apneic theta increase may reflect resynchronization or progression into a different sleep state, although it should not be described definitively as a rebound without comparison with apnea-free transitions.

The principal finding was that hippocampal activity was not confined to the respiratory pause or recovery period: changes in single-neuron firing and local field potentials frequently preceded the cessation of breathing. These findings suggest that the hippocampus participates in a neural state associated with impending apnea rather than responding exclusively to the interruption of respiration. This also supports viewing central apnea as part of an integrated visceral event. In the same experimental model, spontaneous central apneas were accompanied by coordinated cardiac and gastrointestinal changes, some of which began before respiratory arrest (Limanskaya et al., 2020). More broadly, hippocampal neurons and LFP activity show sleep-dependent coupling with respiratory, cardiac, gastric, and duodenal signals (Levichkina et al., 2026). The present pre-apneic hippocampal responses may therefore represent participation in, or monitoring of, a coordinated interoceptive state involving several visceral systems. Under this interpretation, respiratory arrest is the most visible component of a broader neural-visceral transition rather than an isolated failure of the respiratory rhythm generator. This possibility does not require the hippocampus to act as the primary apnea generator; it may instead integrate visceral input, modulate limbic-autonomic output, or signal a network state in which respiratory arrest becomes more likely.

The predominance of pre-apneic hippocampal responses is compatible with different yet nonexclusive interpretations. First, hippocampal output may contribute to initiating or permitting respiratory arrest through indirect projections involving the amygdala, hypothalamus, periaqueductal gray, and parabrachial complex (Ajayi et al., 2018; Schottelkotte and Crone, 2022). Second, a common sleep-transition or arousal network may simultaneously alter hippocampal activity and brainstem respiratory drive. Third, the hippocampus may respond to subtle changes in breath amplitude, nasal airflow, pulmonary feedback, or blood gases that begin before the operationally defined onset of apnea. The frequent occurrence of augmented breaths and movements before apnea is particularly relevant because both events can modify hippocampal activity independently of the subsequent respiratory pause. Poe et al. (1996) demonstrated hippocampal changes surrounding both sighs and apnea in freely behaving cats. Our recent findings also highlight the increased synchronization between prominent respiratory events and hippocampal activity during sleep (Levichkina et al., 2026). Consequently, temporal precedence argues against an explanation based solely on the absence of breathing but does not by itself demonstrate that the hippocampus initiates apnea. Comparisons with augmented breaths, movements, and sleep transitions not followed by apnea would help distinguish an apnea-specific precursor from a more general transition-related signal.

In conclusion, spontaneous central apnea in healthy cats was associated with coordinated changes across hippocampal single-neuron, multiunit, and LFP activity. The frequent appearance of hippocampal changes before respiratory arrest argues against an exclusively downstream response to the absence of breathing. The findings instead identify a pre-apneic brain state that may involve hippocampal modulation of respiration, early processing of respiratory or visceral signals, or common regulation by sleep-transition networks. Central apnea may therefore be embedded within a distributed, sleep-dependent reorganization of hippocampal, cortical, respiratory, and autonomic activity. Determining whether the hippocampus contributes causally to this transition will require matched non-apneic controls, larger datasets, and temporally precise perturbation experiments.

**Figure 13.**
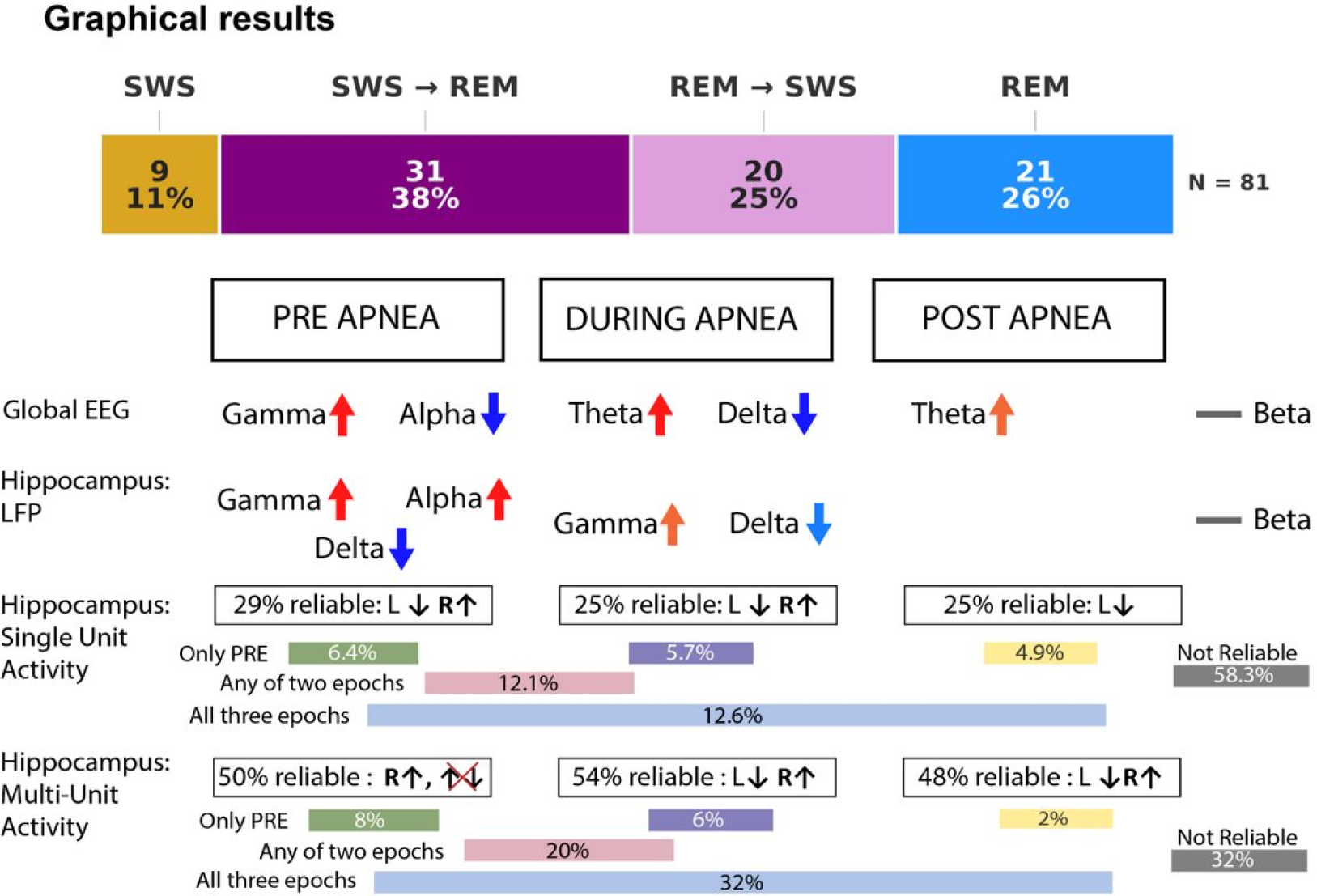
Overview of the main changes of hippocampal activity before, during, and after the episodes of central sleep apnea.

## STATEMENTS

### Data Availability Statement

The raw data that support the findings of this study are openly available in the repository:10.5281/zenodo.23166127.

### Ethics Statement

The Russian foundations distributing scientific funding conduct an ethics evaluation of every research proposal prior to making a decision regarding financial support for a particular study. This evaluation is performed by the Council of Reviewers. Upon receiving funding support from the Russian Foundation for Basic Research (RFBR), an ethical assessment of the presented research was conducted also by the Institutional Scientific Councils of the IITP, Russian Academy of Sciences, guided by the Ethical Principles for the Maintenance and Use of Animals in Neuroscience Research (Zimmermann, 1987).

### Author Contributions

EL and AL designed the study and collected the data. EL AL, and RO wrote the first draft of the manuscript. AL analyzed data. All authors contributed to manuscript revision, read and approved the submitted version of the paper.

## Acknowledgements

Ivan Nikolaevich Pigarev is gratefully acknowledged by the other authors for his original contribution to inspiring the study of natural sleep apnea, as well as for his input into the conceptualization, data collection, and performance of surgeries prior to his unfortunate death on 15 July 2021.

